# Predictive analysis of lysate-based cell-free metabolism enabled by automated construction of mechanistic kinetic models

**DOI:** 10.64898/2026.12.16.774626

**Authors:** Margaret Cook, Diego Alba Burbano, Ryan Cardiff, Adel Heydarabadipour, Herbert M. Sauro, James M. Carothers

**Affiliations:** Molecular Engineering & Sciences Institute and Center for Synthetic Biology, University of Washington, Seattle, Washington, USA; Department of Chemical Engineering, University of Washington, Seattle, Washington, USA; Department of Bioengineering, University of Washington, Seattle, Washington, USA

**Keywords:** Metabolic modeling, kinetic models, cell-free bioproduction, carbon-conserving, automated model construction

## Abstract

Cell-free metabolic engineering offers a promising platform for sustainable bioproduction, but endogenous metabolism within crude lysates can influence pathway performance in ways that are difficult to predict and control. Kinetic models can describe these systems, yet constructing and parameterizing large mechanistic models remains challenging. Here, we present an integrated workflow for automated construction, fitting, and analysis of kinetic metabolic models for lysate-based cell-free systems. We developed FRENDA (Fast Retrieval of ENzyme DAta), a framework integrating proteomic and metabolomic measurements with biochemical databases to assemble reaction networks and retrieve or predict kinetic parameters and metabolite concentrations. We applied this workflow to a commercially available *Escherichia coli* transcription-translation system and generated iMC057, a 57-reaction kinetic model fit to 737 metabolite measurements across 48 conditions. Parallel particle swarm optimization identified parameter sets that recapitulated responses to metabolite supplementation, heterologous enzyme expression, and lysate dilution. Model simulations revealed metabolic reorganization in response to these interventions, including a shift from glycolysis-dominated metabolism in undiluted lysate toward increased pentose phosphate pathway utilization with dilution. Simulation of a carbon-conserving malate biosynthesis pathway corroborates experimental results showing the dilution-dependent flux partitioning between engineered and endogenous metabolism. A code-capable large-language model (LLM) executed iMC057 for multi-objective design space analysis and implemented FRENDA to generate, reason over, and optimize 30 *de novo* models for lysate-based bioproduction of 20 products from 10 low-cost feedstocks. Together, these results establish a generalizable framework for generating predictive kinetic modeling of lysate-based cell-free metabolism and demonstrate how mechanistic models can support engineered bioproduction design.

**Graphical abstract:** 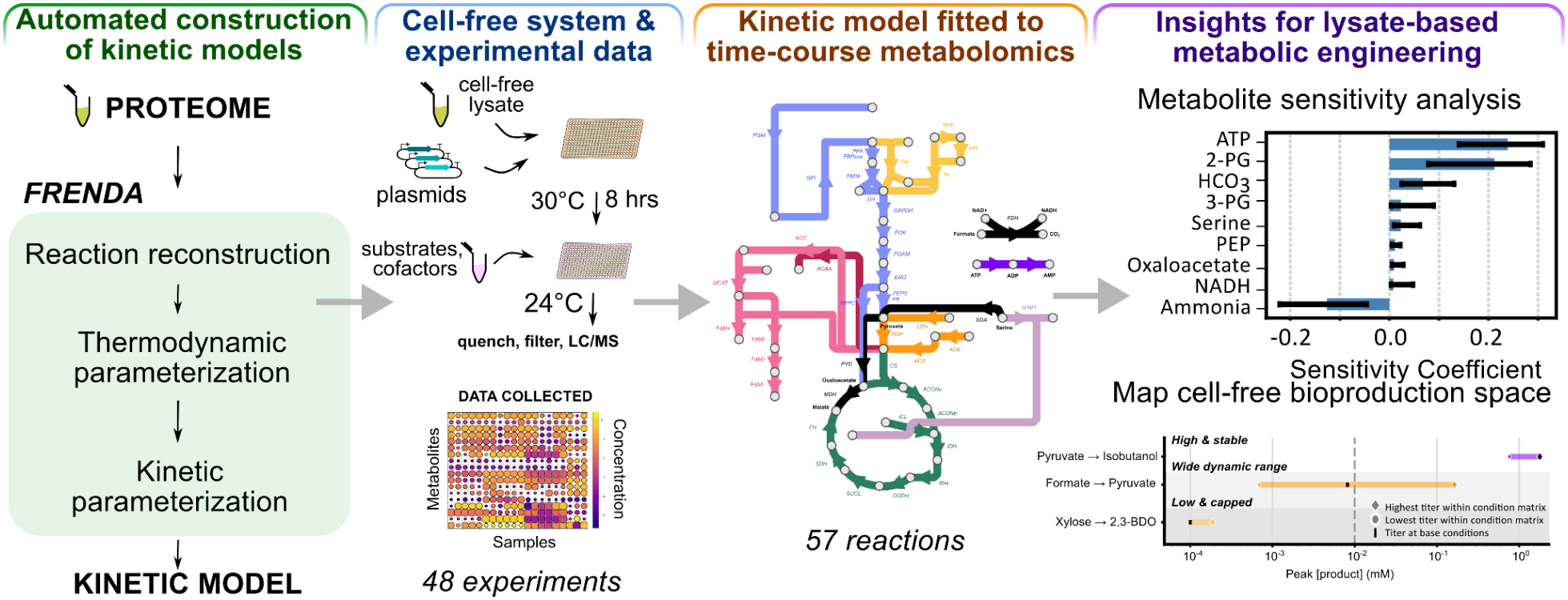

**Highlights:**

● FRENDA builds kinetic models from proteomics, biochemical databases and ML predictors
● Global optimization fit a 57-reaction model to metabolomic data from 48 experiments
● Analysis shows that simple perturbations greatly reshape endogenous lysate metabolism
● Simulations reveal impact of endogenous metabolites on engineered pathway production
● Agentic, coding LLMs can execute kinetic models to map bioproduction design spaces

## 1. Introduction

Lysate-based cell-free systems enable biological processes to be studied and engineered outside living cells, making them versatile platforms for synthetic biology, yet their endogenous metabolism operating outside its native cellular context can make their behavior difficult to predict and control (Claassens et al., 2019; Dudley et al., 2015; Lim and Kim, 2019; Rasor et al., 2021a). These systems are produced by lysing actively growing cells and processing the cell extracts, which retain much of the endogenous biochemical machinery required to support metabolism, transcription, and translation (Hunt et al., 2025). These capabilities have been exploited for cell-free protein manufacturing, characterizing genetic parts and circuits, biosensing and diagnostics, rapid enzyme screening, and multi-enzyme cascades for the bioproduction of valuable chemicals (Garenne et al., 2021a; Kellner et al., 2019; Lee and Kim, 2024; McManus et al., 2021; Rasor et al., 2027).

The same endogenous metabolism that enables crude lysates to support these applications also complicates their engineering. Residual metabolic activity supports often-desirable processes such as ATP regeneration, amino acid biosynthesis, and cofactor recycling, yet it can also consume substrates, degrade desired products or intermediates, or divert flux away from engineered pathways (Cardiff et al., 2025; Dinglasan and Doktycz, 2023; Garcia et al., 2021; Rasor et al., 2021b; Westenberg et al., 2025). Depending on the application, these activities may be beneficial or detrimental. Consequently, lysate production is tailored to an end application through changes in cell culturing conditions, extract preparation, buffer composition, metabolite supplementation, and lysate dilution, each of which alters the balance between endogenous metabolism and engineered function (Hunt et al., 2025). Because gene expression and heterologous pathways operate within this metabolically active environment rather than in isolation, these interventions can produce complex and sometimes unintuitive changes in system behavior.

Understanding and controlling these interactions requires predictive models of endogenous metabolism. While constraint-based approaches have been highly successful for describing cellular systems operating near steady state (Horvath et al., 2019; Huber et al., 2024; J. P. Martin et al., 2023; van Sluijs et al., 2024), they are less suited to cell-free systems, which lack a clear biological objective function and often exhibit strongly dynamic behavior (Fang et al., 2020). Dynamic kinetic models are better positioned to capture transient metabolite dynamics, cofactor utilization, and enzyme-level regulation that govern lysate behavior (Horvath et al., 2019; J. P. Martin et al., 2023; Yasemi and Jolicoeur, 2021). However, constructing large kinetic models remains labor intensive because network structure, rate laws, and kinetic parameters must typically be assembled through extensive manual curation. This challenge is becoming increasingly important as cell-free platforms expand beyond traditional model organisms and toward organism-specific lysates with distinct metabolic capabilities (Böhm et al., 2024; Zemella et al., 2015).

This growing diversity highlights the need for scalable and reproducible workflows for constructing kinetic models of cell-free metabolism. Existing reconstruction tools such as RAVEN (Wang et al., 2018) can generate draft metabolic networks from genomic information, which can be effective for living systems. However, the active metabolic network of a crude lysate is determined by the enzymes retained during extract preparation rather than the genome alone. Proteomic measurements therefore provide a more direct description of the functional metabolic state of a lysate and represent a natural starting point for model construction.

To address these limitations, we developed FRENDA (Fast Retrieval of ENzyme DAta), a workflow for constructing and parameterizing kinetic metabolic models directly from cell-free proteomic and metabolomic measurements. FRENDA integrates experimental data with curated biochemical databases such as BRENDA (Chang et al., 2021; Schomburg et al., 2002), to identify reactions, retrieve available kinetic parameters, estimate missing values using machine learning models trained on enzyme sequence and substrate structure features, and generate executable models in Antimony (Smith et al., 2009) and SBML formats (Hucka et al., 2015). To support parameter estimation, we also developed a scalable optimization framework that combines population-based global optimization with fast model simulation and distributed computing (Biscani and Izzo, 2020; Welsh et al., 2023). Together, these tools enable rapid assembly and calibration of large kinetic models while maintaining user control over model structure and assumptions.

We applied this framework to generate a kinetic model of a commercially available *E. coli* cell-free transcription and translation system (myTXTL) (Garenne et al., 2021b). Previous studies have demonstrated that relatively simple interventions can produce dramatic changes in lysate-based cell-free bioproduction. For example, heat treatment of crude lysate expressing a thermophilic pathway increased glycine/serine yields from 30% to 88% of the theoretical maximum (Westenberg et al., 2025); optimization of heterologous enzyme expression ratios increased glycine/serine production from undetectable levels to 0.44 mM (44% of the theoretical yield) (Chowdhury et al., 2024); and 200-fold dilution of crude lysate, together with supplementation of a small-molecule inhibitor to block a competing pathway, reduced competing endogenous activity more than sixfold while increasing pathway-dependent malate production 2.5-fold (Cardiff et al., 2025). We therefore used the resulting model to investigate how these perturbations, including lysate dilution, metabolite supplementation, and heterologous enzyme expression levels reshape metabolic flux. We further examined interactions between endogenous metabolism and a heterologous carbon-conserving malate production pathway to identify strategies for improving yield and carbon efficiency (Cardiff et al., 2025). Finally, we explored the use of code-capable large language models (LLMs) as interfaces for mechanistic model interrogation and hypothesis generation (Clark-ElSayed et al., 2025).

Overall, this work demonstrates how automated kinetic modeling frameworks can be combined with experimental data to systematically investigate the complex metabolism of lysate-based cell-free systems. By streamlining model reconstruction, parameterization, and analysis, the presented workflow enables predictive simulations that connect perturbations to systems-level metabolic behavior. More broadly, these results highlight the potential of mechanistic models as computational substrates for AI-assisted analysis capable of integrating simulation and biochemical reasoning.

## 2. Methods

### 2.1 Cell-free protein synthesis reactions

The cell-free system was acquired from Arbor Biosciences (myTXTL Pro Cell-Free Expression Kit, Cat. 541000). For each experiment, the cell-free system extract (CFS) was thawed on ice, pooled into a 1.5 ml Eppendorf tube, vortexed, and briefly centrifuged using a mini benchtop centrifuge to ensure homogeneity across samples. For reactions containing three or fewer genes, reactions were assembled on ice from the CFS, purified DNA, and necessary cofactors. The CFS was pipette mixed and added to each PCR tube in 7.5 μL for a final volume of 10 μL. PCR tubes were incubated overnight at 30 °C. For reactions involving more than three genes, plasmids and cofactors were dispensed with an acoustic liquid handler (Labcyte Echo 525) into Labcyte 384-well destination plates (001–14555). The 384-well plates were then incubated at 30 °C overnight.

### 2.2 Cell-free bioproduction reactions

Cell-free bioproduction reactions were mixed in 25 μL containing 2.5 μL of CFE-expressed enzymes. CFE-expressed enzymes were diluted in 10 mM Tris pH 8 prior to adding if they were diluted beyond 10-fold in the final reaction. Bioproduction reactions were performed in 50 mM HEPES pH 8. For reactions containing three or fewer enzymes, reactions were assembled manually from the CFE-expressed enzymes and necessary substrates and cofactors. For reactions involving more than three enzymes, enzymes and chemicals were mixed with an acoustic liquid handler (Labcyte Echo 525) into 96-well V-bottom plates (Costar, Cat. 3363). The plates were sealed with a foil adhesive (Thermo, AB0626) and the reactions were run for 4–8 h at room temperature. In general, reactions containing three or fewer enzymes were run for 4 h, while larger reactions were run for 8 h. Longer reaction times were used for reactions involving *Pyc* because of its slower reaction progress. At the end of the reaction, samples were quenched with 2 vol of acetonitrile to denature proteins. The entire sample volume was then filtered using 96-well 0.2 μm Supor membrane plates (Cytiva: 8019) and centrifuged in an Eppendorf Centrifuge 5810 equipped with the plate rotor for 5 min at 1,500 rcf. Samples were then either analyzed via LC/MS or stored at −20 °C until ready for analysis.

### 2.3 Metabolite quantification with LC/MS

Samples were analyzed using an Agilent 6530 LC/Q-TOF operated in negative ion mode with a BEH Amide 50 mm column (Waters, 186004800). Standard curves were prepared by spiking known amounts of metabolites into diluted cell-free extract and HEPES buffer. For LC/MS analysis, the aqueous phase was LC/MS-grade water, and the organic phase was 95:5 acetonitrile:water with 10 mM ammonium acetate and 0.04% v/v ammonium hydroxide. The aqueous/organic gradient was run as follows: 5:95 for 2.5 min, ramp to 33.5:66.5 over 5 min, ramp to 40:60 over 1 min, hold at 40:60 for 1 min, and return to 5:95 over 1 min. The flow rate was held at 0.5 mL/min.

### 2.4 FRENDA for constructing and parameterizing cell-free system models

We developed FRENDA (Fast Retrieval of ENzyme DAta), a pipeline for automated construction and initialization of kinetic metabolic models from proteomics and metabolomics data. Proteomics inputs are provided as Enzyme Commission (EC) numbers with relative or absolute abundances. These inputs are mapped to KEGG entries to retrieve associated reactions and corresponding substrates and products (Kanehisa et al., 2025, 2016). Users may specify whether to include all reactions annotated for each enzyme or restrict the model to a subset such as the primary reaction, enabling control over network scope.

Kinetic parameters are obtained by combining database retrieval and machine learning prediction. When available, experimentally measured values are incorporated; otherwise, parameters are estimated using the CatPred framework, which predicts k_cat_ and K_M_ values from protein sequences and metabolite structures (Boorla and Maranas, 2025). The required CatPred inputs, protein sequence and metabolite SMILES string (Weininger, 1988), are fetched from UniProt (“UniProt,” 2022) and PubChem (Kim et al., 2025), respectively. Thermodynamic equilibrium constants are calculated using eQuilibrator (Beber et al., 2022). Initial metabolite concentrations are assigned hierarchically using experimental measurements, literature values, or imputed averages.

FRENDA outputs a human-readable table containing reactions, metabolites, and associated parameters. Rate laws are assigned at this stage, with the common modular rate law used by default (Liebermeister et al., 2010). The model is then converted into an executable form using F2A (FRENDA-to-Antimony), which generates an Antimony representation that can be exported to SBML. The resulting SBML model can be used for simulation and downstream analysis.

### 2.5 Model fitting to metabolomics data with parallel particle–swarm optimization

Model parameters were refined by fitting simulated metabolite trajectories to experimental metabolomics data. Because the resulting optimization problem is non-linear and non-convex, we used particle–swarm optimization (PSO), a population-based global optimization algorithm well suited for high-dimensional parameter spaces (Biscani and Izzo, 2020; Kennedy and Eberhart, 1995; Medley et al., 2019; Moles et al., 2003; Nayak et al., 2023).

To efficiently implement optimization algorithms in parallel and parameterize our cell-free system (CFS) models, we combined pygmo (Biscani and Izzo, 2020), a Python library that implements optimization algorithms in parallel using ipyparallel for task distribution, with libRoadRunner (Welsh et al., 2023), a library for compiling SBML models directly into machine code for faster execution. These libraries were packaged into a Docker image for deployment, creating a flexible framework for running many model simulations across multiple processors or machines. In this work, model simulations were performed on the University of Washington HYAK high-performance computing cluster using 15 Intel Xeon Gold 6230 CPU @ 2.10 GHz with 40 logical processors each.

We fit the CFS models to experimental data from Cardiff et al., 2025, supplemented with additional key metabolite measurements, totaling 19 metabolite concentrations (malate, pyruvate, serine, glycine, NADH, CoA, acetyl-CoA, succinate, fumarate, citrate, ATP, glyoxylate, ADP, AMP, NAD+, cis-aconitate, 2-oxoglutarate, lactate, and phosphoenolpyruvate) across 48 conditions involving varying metabolite supplementation, enzyme additions, and dilution factors, with time-course data available for a subset of conditions. For each metabolite, the peak area measured in the 0 mM standard was used as the operational limit of detection (LOD). Each metabolite fell within the quantifiable range of its standard curve in at least one experimental condition. Nonzero measurements below this threshold were imputed as one-tenth of the LOD, whereas samples with no detectable peak were assigned one-hundredth of the LOD. In total, our dataset contained 737 measurements. All experimental conditions and metabolite measurements are given in Supplementary Tables S1 and S2, respectively.

To fit the models, we minimized the difference between the simulated metabolite profiles to the training metabolite measurements. Specifically, we minimized the weighted root mean square error (RMSE) for all metabolites across all conditions. When time course data was available we also minimized the RMSE of the change in concentration over time. To minimize RMSE, we employed PSO with a local-best neighborhood topology and velocity clamping (Eberhart and Shi, 2000). We used a high inertia weight (w = 0.95), low cognitive and social acceleration coefficients (c₁ = c₂ = 0.25) and a maximum velocity of 0.1 of each variable’s range. These settings produce smooth, restrained particle trajectories, which limit velocity explosion and have been shown to be advantageous for high dimensional problems (Oldewage, 2017; Oldewage et al., 2020). In all cases, we used a population size of 600 to match the total number of CPUs.

To evaluate model performance, we divided the dataset into training and testing subsets. Specifically, we trained the model on individual perturbations and evaluated predictive performance on conditions that combined multiple perturbations; for example, the model was trained on characterization data for individual heterologous enzymes and tested on the complete pathway. This resulted in an 84:16 train-test condition split.

### 2.6 Statistical treatment of kinetic parameter uncertainty

The particle-swarm fitting procedure described above converged to multiple distinct parameter regimes with comparable fit quality (Section 3.1.5), and analyses throughout this work used a single representative parameter set (index = 60) drawn from the largest such cluster. To characterize how sensitive downstream simulation outputs are to uncertainty in the fitted kinetic parameters themselves, independent of which optimization cluster was chosen, we performed Monte Carlo perturbation (“jitter”) of this representative set for every reported analysis.

For each jittered draw, every fitted kinetic parameter (turnover numbers, Michaelis constants, equilibrium constants, and the coupling/regulatory terms; 427 parameters out of the 502 total parameters) was independently multiplied by 10^(zσ), where z was drawn from a standard normal distribution and σ = 1/1.645 ≈ 0.608. This calibration was chosen so that approximately 90% of perturbed values fall within one order of magnitude of the original fitted value, matching the reported confidence of CatPred for kinetic parameter estimation (Boorla and Maranas, 2025). Exogenous-target parameters controlling experimentally specified conditions (substrate doses, cofactor additions, dilution factor) and the four global scaling parameters relating fitted to nominal enzyme/metabolite concentrations were held fixed at their original values in every draw, since these reflect experimenter-controlled inputs rather than measurement uncertainty.

Thirty independent draws were generated per analysis. A draw was excluded from the resulting ensemble if the perturbed parameter set caused the ODE integrator to fail, or if it produced a nonphysical result (a negative concentration, or a concentration exceeding 100 mM given the low-millimolar scale of all relevant metabolite pools); depending on the specific analysis, this excluded roughly 5-15% of draws. Reported values throughout this work are the median across the resulting ensemble, with error bars or shaded bands denoting the 25th-75th percentile (interquartile) range, except where noted otherwise.

### 2.7 Annotation of SBML file

To annotate our model’s SBML file and align with community best practices (Cook et al., 2026; Sauro et al., 2026), we built and released Antotate, a Python package for bulk annotation of Antimony models (https://github.com/carothersresearch/Antotate). Given an Antimony file as input, Antotate parses species names and queries the eQuilibrator API to identify corresponding database identifiers. The resulting annotations are appended to the Antimony file in the same format used for manual annotation.

Because eQuilibrator’s compound-name matching is approximate and relies on edit distance, annotation quality depends on the similarity between model species names and standard chemical names. Antotate is therefore most reliable for models that use recognizable metabolite identifiers and should be considered a preliminary annotation tool. To support manual review, Antotate also returns a CSV file containing confidence scores for each annotation, ranging from 0 to 1. All incorrect annotations were corrected manually before finalizing the model.

### 2.8 Visualization of metabolic map

The model was initially visualized using SBMLNetwork 0.5.12 (Heydarabadipour et al., 2025), with code available in the study Github repository (https://github.com/carothersresearch/Cell-free-modeling). Instructions for reproducing the SBML visualization are also included in the model SBML file. Final positioning and aesthetic adjustments were made in Inkscape.

### 2.9 Kinetic model simulation framework

The kinetic model of *Escherichia coli* cell-free metabolism is provided in both Antimony format (Supplementary File S1) and SBML format in the study GitHub repository (https://github.com/carothersresearch/Cell-free-modeling). All simulation experiments were performed using the Tellurium modeling framework with the libRoadRunner simulator on Python 3.12.11. Jupyter notebooks containing the code required to reproduce each computational experiment are also provided in the GitHub repository. For each computational experiment requiring model simulation, the same representative parameter set (index = 60) was used, either directly or, where parameter uncertainty was assessed, as the basis for Monte Carlo perturbation (Section 2.6).

For some simulations, model reactions were organized into eight metabolic modules using the KEGG pathway definitions: TCA cycle, glycolysis/gluconeogenesis, pentose phosphate pathway, fatty acid biosynthesis, fatty acid β-oxidation, pyruvate metabolism, glycine and serine metabolism, and energy and nucleotide metabolism. Lysate dilution was implemented as a scalar factor applied globally to enzyme and metabolite concentrations.

### 2.10 Endogenous flux profiling across dilution factors

For each analysis below, the model was simulated across a range of dilution factors, and instantaneous reaction rates were sampled at defined time points over a 4-h window. These rates were aggregated to the reaction or module level as described below to yield the flux metrics used in the corresponding figures.

To characterize how flux is distributed across metabolic modules over time, module flux was profiled at four dilution factors (*d* = 200, 100, 50, 10), with rates sampled at 1-h intervals and summed within each module. Module flux was divided by module size to give a mean per-reaction rate, then normalized to total absolute flux across all modules at each time point to yield fractional contributions; total absolute flux was co-plotted on a secondary axis. One stacked area chart was generated per dilution factor.

To characterize the relationship between dilution and cumulative module activity, seven dilution factors (*d* = 20, 100, 50, 30, 20, 15, 10) were tested, each simulated in 5-min increments up to 4 h. Total integrated flux per reaction was calculated with the trapezoidal rule (Δt = 300 s), then summed across constituent reactions per module and plotted against dilution factor. The half-maximum dilution factor was calculated by linear interpolation.

To investigate reaction-specific fluxes across the network, integrated flux was computed at the same four dilution factors above (*d* = 200, 100, 50, 10), with rates sampled every 30 min and integrated with the trapezoidal rule (Δt = 1800 s) to yield net integrated flux per reaction. Reactions were ordered by module, with module boundaries demarcated.

### 2.11 Metabolite spike-in to empty lysate analysis

To predict metabolic sinks for exogenously supplied intermediates, three metabolites were individually spiked into simulated cell-free reactions: malate (5 mM), pyruvate (5 mM), and serine (5 mM). For each spike, a paired no-spike control simulation was run at two dilution factors (*d* = 10 and 200) over a 4-hour time course. The difference Δ[metabolite] = [spike] − [no-spike] was computed for each metabolite at the corresponding dilution factor.

### 2.12 Heterologous pathway enzyme and substrate perturbation analyses

A four-enzyme heterologous reductive pathway was modeled within the cell-free extract at d = 200, comprising formate dehydrogenase (*Fdh*, hEC11719), malate dehydrogenase (*Mdh*, eEC11137), pyruvate carboxylase (*Pyc*, hEC6411), and serine deaminase (*Sds*, hEC43117), each at a nominal concentration of 0.001 mM when present. Baseline cofactor and substrate supplementation was serine (1 mM), formate (10 mM), NADH (1 mM), ATP (1 mM), acetyl-CoA (1 mM), and bicarbonate (10 mM). For each analysis below, one or more parameters were varied against this baseline and the model was simulated for 4 h; final L-malate concentration was extracted as the readout in all cases.

To identify which enzyme combinations are required for malate production, eight conditions were compared: the no-enzyme control supplemented with oxaloacetate; *Mdh* alone; *Fdh* alone; *Mdh* + *Fdh*; the no-enzyme control supplemented with pyruvate; *Mdh* + *Fdh* + *Pyc*; the no-enzyme control supplemented with serine; and the full four-enzyme pathway.

To identify steps that limit flux within the pathway, each enzyme was individually titrated at three concentrations (0, 0.001, 0.005 mM) against a fixed background of the remaining three enzymes at 0.001 mM. This was repeated in three substrate contexts: oxaloacetate (1 mM), pyruvate (1 mM), and serine (1 mM) as the sole supplemented carbon source.

To characterize substrate dependence of pathway output, the full four-enzyme set was held at baseline conditions (*Pyc* = 0.05 mM, *Sds* = 0.05 mM, *Fdh* = 0.025 mM, *Mdh* = 0.025 mM) while serine, pyruvate, and oxaloacetate were each individually titrated over ten concentrations spanning five orders of magnitude (0, 0.01, 0.5, 1, 5, 10, 20, 50, 100, 1000 mM), with other cofactor and metabolite concentrations held at baseline.

### 2.13 Dilution titration and pathway attribution for malate and CO_2_ production

The full four-enzyme heterologous pathway (*Pyc* = 0.05 mM, *Sds* = 0.05 mM, *Fdh* = 0.025 mM, *Mdh* = 0.025 mM) with serine supplementation (1 mM) was simulated across five dilution factors (d = 200, 100, 50, 20, 10) for 4 h.

To characterize how dilution affects pathway output, final L-malate and final CO₂ concentrations were recorded per condition and plotted against dilution factor on a log-scaled axis.

To distinguish endogenous TCA cycle contributions from heterologous (rTCA) contributions to malate production, fluxes through the two malate-producing reactions, fumarate hydratase (R25, rTCA) and malate dehydrogenase (R20, TCA), were tracked over the same simulations, sampled at 30-min intervals and integrated with the trapezoidal rule (Δt = 1800 s).

### 2.14 Metabolite sensitivity analysis

To identify metabolites whose initial concentrations most strongly influence malate production, a metabolite sensitivity analysis was performed across the 76 modeled metabolite species. A reference simulation was first run under standard conditions (*d* = 200, full four-enzyme heterologous pathway at 0.001 mM each, with cofactor supplementation as described in section 2.12) for 4 h, yielding a baseline final L-malate concentration. For each metabolite, two paired perturbation simulations were then performed: one in which the initial metabolite concentration was increased 100-fold from its calibrated value, and one in which it was decreased 100-fold, with all other parameters held at their reference values. The final [L-malate] at t = 4 h was recorded for each perturbation.

A dimensionless sensitivity coefficient was computed for each metabolite as:

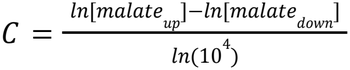

where [malate]_up_ and [malate]_down_ are the endpoint malate concentrations under the 100-fold increase and 100-fold decrease conditions, respectively, and ln(10⁴) normalizes for the total (10,000-fold) perturbation range. This coefficient expresses, in log-fold-change terms, how much endpoint malate concentration shifts in response to the imposed 100-fold up/down shift in a metabolite’s starting concentration. The sign of C indicates the direction of the relationship (positive values indicate that increasing the metabolite increases malate production; negative values indicate the reverse), while its magnitude indicates the strength of the sensitivity, with |C| = 1 corresponding to a log-for-log scaling between metabolite and malate over this range.

Our experiments involved time dependent changes and we were therefore unable to use the steady state control coefficients as defined in Metabolic Control Analysis (MCA) (Moreno-Sánchez et al., 2008; Wildermuth, 2000). Instead, our coefficient departs from MCA in three respects: perturbations are applied to initial metabolite concentrations rather than enzyme activities; the perturbation is a large finite range (10⁴-fold total) rather than infinitesimal; and the response variable is a time-course endpoint rather than a steady-state flux. Accordingly, we refer to it here as a metabolite sensitivity coefficient rather than an MCA control coefficient.

### 2.15 LLM-guided investigation of engineered pathway design space

All analyses described in Sections 2.16-2.21 were performed by Claude Code (Claude Sonnet 4.6), an agentic command-line coding assistant, operating with read/write access to a local project directory containing the parameterized model file (iMC057, Antimony format), the fitted kinetic parameter ensemble, and a markdown reference document describing the cell-free system. Claude Code used libRoadRunner (v2.7.0), an installed simulation engine for systems biology models, to execute simulations of the kinetic model (Somogyi et al., 2015). The base-case reflected exogenous supplementation of 1 mM ATP, 1 mM acetyl-CoA, 10 mM sodium bicarbonate, 10 mM hydroxycitrate, 1 mM NADH, 1 mM NADPH, 10 mM formate, and 1 mM L-serine, with the heterologous pathway enzymes formate dehydrogenase (*Fdh*, hEC11719) and malate dehydrogenase (*Mdh*, eEC11137) expressed at half the concentration of pyruvate carboxylase (*Pyc*, hEC6411) and serine deaminase (*Sds*, hEC43117).

### 2.16 Malate bioproduction improvement design campaign

Building on the manually curated intervention analyses described in Sections 2.12–2.14, Claude Code was used to systematically explore the same design space using the methodology described in Section 2.15. Candidate designs were organized into 17 thematically grouped sets of single- and multi-lever perturbations relative to the base-case (Section 2.15). These included sweeps of lysate dilution factor (*d* = 10–400); citrate synthase (eEC2331) and fumarase (eEC4212) knockdown, individually and in combination across six knockdown levels; a ten-point L-serine dose-response sweep (2–100 mM); co-supplementation sweeps of bicarbonate/formate, ATP/acetyl-CoA, and NADH/NADPH; ten alternative allocations of the 150 µM heterologous-expression budget across *Pyc*, *Fdh*, and *Sds*; a six-point *Mdh* overexpression sweep with the remaining expression budget divided equally between *Pyc* and *Sds*; eight individual knockdown/overexpression variants targeting enzymes competing for shared metabolite pools; a six-point reaction-duration sweep (30 min–24 h); glycine and CoA supplementation; and multi-lever combinations pairing dilution with knockdown and/or serine supplementation, including several stacked-intervention designs.

Claude Code simulated each candidate design for its specified duration (4 h unless otherwise varied) using the framework described in Section 2.9. Final L-malate titer and the rTCA selectivity ratio (described in Section 2.13) were recorded for each design.

Candidate designs were evaluated sequentially in the order generated. A design was retained if it exceeded at least one previously retained design in either final malate titer or rTCA selectivity, or if it introduced a mechanistic lever not represented among previously retained designs and improved on the base case for at least one objective. This procedure yielded 125 designs in addition to the base case. The first 100 designs, as well as the base case where indicated, were used for the random forest and correlation analyses described in Section 2.17.

Independently of this systematic campaign, Claude Code generated a small, hand-staged sequence of six designs (T0–T5), built up one lever at a time through iterative reasoning rather than an automated search. T0 was the base case. T1 tested the single highest-leverage lever, reduced dilution (*d* = 10), alone. T2 added citrate synthase and fumarase knockdown to 1% of native expression, to recover the selectivity lost at the higher lysate concentration introduced by T1. T3 additionally increased exogenous serine to 10 mM to relieve the next limiting substrate. T4 branched from T3 by using a more conservative dilution (*d* = 25) to probe the yield–selectivity tradeoff. T5 combined the most aggressive setting tested for each lever: *d* = 10, citrate synthase and fumarase knockdown to 1% of native expression, and 50 mM serine. Because this sequence explored six hand-chosen conditions rather than a systematic range, the specific magnitude of each step (e.g., 10 mM vs. 50 mM serine) reflects qualitative reasoning about direction and scale rather than an optimized value. T5 was the highest-performing design within this staged sequence (final malate 2.835 mM) and was used for the synergy analysis in Section 2.18.

### 2.17 Random forest feature importance analysis

To characterize the relationship between design variables and the two campaign objectives, the 100 accepted campaign designs described in Section 2.16, excluding the base case, were analyzed using random forest regression implemented in scikit-learn. Twenty-three numeric design parameters were used as predictors, including dilution factor, heterologous enzyme expression levels, endogenous enzyme knockdowns, and exogenous metabolite supplementation.

To avoid the differing raw scales of the design parameters influencing the standardized predictor matrix, predictors were natural-log transformed prior to standardization to zero mean and unit variance (scikit-learn StandardScaler); parameters that could take a value of zero (e.g., exogenous supplementation of metabolites) were transformed with log1p.

Two random forest regression models (RandomForestRegressor; n_estimators = 500, max_depth = 6, random_state = 42) were fitted to the standardized predictor matrix. One model predicted the final L-malate titer, and the other predicted log_10_(rTCA ratio + 1). Infinite rTCA ratios, which occurred when no TCA-route malate production was detected, were assigned a value equal to ten times the largest finite ratio observed in the dataset.

Feature importance was quantified using the impurity-based importance returned by the fitted models (.feature_importances_), with importances normalized to sum to 1 across the 23 predictors. Models were fitted using the complete design set without a held-out test set because the analysis was intended to characterize variable associations within the explored design space rather than evaluate out-of-sample predictive performance.

### 2.18 Synergy analysis of combined interventions

To evaluate interactions among the four interventions comprising the T5 design (reduced dilution, citrate synthase knockdown, fumarase knockdown, and L-serine supplementation), two complementary analyses were performed.

First, a full 2⁴ factorial design was constructed in which each intervention was set to either its base-case value (“off”) or its T5 value (“on”): dilution factor (*d* = 200 or 10), citrate synthase knockdown (100% or 1% activity), fumarase multiplier (100% or 1% activity), and L-serine supplementation (1 or 50 mM). All other model parameters were held at their base-case values. All 16 combinations were simulated for 4 h, and final L-malate titer was recorded.

A naive additive prediction was calculated as the base-case titer plus the four individual single-intervention effects, where each effect was defined as the change in titer produced by applying that intervention alone. The excess of the fully combined T5 titer above this additive prediction was expressed as a percentage of the summed single-intervention effects.

The complete factorial dataset was additionally decomposed using the standard 2^k^ factorial effects estimator: interventions were coded as −1 (off) or +1 (on), and the effect of each subset of interventions was calculated as twice the mean, across all 16 conditions, of the product of the coded levels and the observed titer. This yielded four main effects, six two-way interactions, four three-way interactions, and one four-way interaction, quantifying the extent to which each subset of interventions interacts synergistically or antagonistically beyond their individual contributions.

Second, a targeted mechanistic analysis was performed for the dilution × citrate synthase interaction. Time-resolved forward and reverse fluxes through citrate synthase (R46) and the rTCA malate-producing reaction (R25) were recorded during 4-h simulations at *d* = 200 and *d* = 10, with and without citrate synthase knockdown. The corresponding time courses of acetyl-CoA and L-malate were also recorded.

To quantify the dependence of citrate synthase activity on dilution, net citrate synthase flux was calculated as forward minus reverse flux across a 12-point dilution scan (*d* = 10–200) under both native and knockdown expression. For each dilution factor, net flux was summarized by its time-average, calculated by trapezoidal integration, and its maximum value. These values were compared with the corresponding percent change in final L-malate titer resulting from *citrate synthase* knockdown.

### 2.19 *De novo* design of heterologous biosynthetic pathways

To explore the cell-free bioproduction design space through the combination of automated model construction and LLM reasoning, Claude Code was tasked with proposing ten candidate starting substrates for heterologous pathway engineering. Candidate substrates could either be present in the model’s native metabolism or be orthogonal to it. For each substrate, Claude Code was instructed to evaluate feedstock cost, sustainability, and expected competition with existing metabolic activity, and to use these considerations to select substrates for pathway design (Supplementary Table S5). For each selected substrate, Claude Code was then instructed to design three pathways leading to mechanistically or chemically distinct products, yielding 30 pathway designs in total (Supplementary Table S6).

Claude Code was instructed to specify the starting substrate, intermediate metabolites, product, cofactor requirements, substrate dose, and any additional exogenous cofactor supplementation for each design. Within these constraints, Claude Code selected an ordered sequence of one to five enzymatic steps for each pathway. Each enzymatic step was assigned an Enzyme Commission (EC) number, and kinetic parameters (kcat, Km for substrates and products, and Keq) were retrieved through FRENDA (Section 2.4).

Claude Code made the choice to use an *Escherichia coli* background by default, querying the most taxonomically appropriate alternative organism where insufficient *E. coli* data were available. This yielded four enzymes parameterized from non-*E. coli* sources: *Cupriavidus necator* for PHA synthase, *Lactococcus lactis* for 2-oxoacid decarboxylase, *Chloroflexus aurantiacus* for the two-step malonyl-CoA reductase pathway, and a *Clostridium sp.* for the lactoyl-/propionyl-CoA transferase reaction.

Claude Code also determined how kinetic parameters were handled when the automated retrieval workflow did not provide an enzyme-specific parameter. When a suitable FRENDA/KEGG entry could not be resolved, Claude Code selected kinetic parameters from the literature or reused parameters from an existing model reaction where appropriate. This treatment was applied to *Fdh*, for which the kinetic parameters previously fitted for the corresponding enzyme in the malate pathway were reused (Section 2.5), and to PHA synthase, for which literature-typical *C. necator* parameters were used. Claude Code also represented the spontaneous condensation of formaldehyde with tetrahydrofolate as a pseudo-enzymatic reaction using fast kinetics.

The resulting pathways were incorporated into the kinetic models using the same automated model-construction workflow as the base model. This workflow implemented reactions using the Common Modular Rate Law and assigned first-order degradation kinetics to newly introduced heterologous enzymes. Each pathway was appended to a copy of the base model as additional Antimony reaction and species definitions, producing 30 standalone pathway models that shared the same underlying crude-lysate network. Substrates orthogonal to native metabolism (glycerol, D-xylose, methanol, glucose, and ethanol) were initialized at the concentrations specified for each design. Substrates overlapping native metabolite pools (formate, acetate, pyruvate, bicarbonate, and S-lactate) were added to the corresponding native background concentrations at simulation initialization. The 150 µM heterologous-expression budget was divided equally among the enzymatic steps of each pathway, without kinetic-parameter-based weighting.

### 2.20 Simulation of the heterologous pathway library

All 30 pathway models were simulated with the same framework described in 2.9 under a common baseline condition of 10-fold lysate dilution (*d* = 10) and a 4-h reaction duration. For this LLM-guided analysis, each pathway model was simulated using a single representative parameter set (index = 60) selected from the corresponding fitted parameter ensemble, rather than the parameter perturbation and ensemble analysis described in Section 2.6. Using a single parameter set provided a consistent basis for directly comparing the simulation results obtained by the LLM with independently performed simulations of the same pathway designs. The original malate-pathway heterologous enzymes (*Pyc*, *Fdh*, and *Sds*) were set to zero in all models such that only the newly introduced pathway was active. For substrates present in the native crude lysate, the corresponding heterologous pathway substrate was initialized at 10 mM in addition to its endogenous concentration. Substrates absent from the native lysate were initialized at 10 mM.

The complete product concentration trajectory was recorded at 400 time points. Both the endpoint product concentration at 4 h and the maximum concentration attained during the simulation were extracted, as some pathways exhibited product depletion following an early maximum. Peak yields were calculated as 100 times the peak change in product concentration divided by the initial substrate concentration.

### 2.21 Global optimization of pathway operating conditions

For each of the 30 pathway designs, lysate dilution factor (*d*) and starting-substrate dose were jointly optimized by grid search to maximize peak product titer. Peak titer rather than yield was used as the optimization objective to avoid favoring low-substrate conditions. A 7 × 7 grid was evaluated for each pathway, with *d* log-spaced across seven values from 10 to 400 and substrate dose log-spaced across seven values from 1 to 100 mM, yielding 49 operating conditions per pathway. All other pathway-specific parameters, including cofactor supplementation and enzyme allocation, were held at their original design values.

Each grid point was simulated for 4 h using 120 time points. Peak product titer was defined as the maximum product concentration sampled over the simulated time course. The best-performing condition for each pathway was subsequently re-simulated using 400 time points to confirm the identified optimum.

To characterize the range of titers obtained across the operating-condition search, all 49 grid-point results were retained for each pathway. Pathways were classified using two predefined thresholds. An absolute-titer threshold of 0.01 mM was used to identify pathways with low maximum product formation. Among pathways exceeding this threshold, a dynamic-range threshold of 10-fold between the maximum and minimum grid-point titers was used to distinguish pathways whose performance was strongly dependent on operating conditions from those with relatively stable performance.

Pathways with a maximum grid-point titer below 0.01 mM were classified as low-yielding. Pathways exceeding this threshold were classified as stable/high-yielding when their grid dynamic range was <10-fold and as tunable when the dynamic range was ≥10-fold.

## 3. Results

### 3.1 Developing workflows for assembling and fitting kinetic models

#### 3.1.1 FRENDA enables rapid construction of kinetic metabolic models

To streamline the construction of kinetic metabolic models, we developed FRENDA, an automated pipeline that integrates proteomics data with biochemical databases and parameter prediction tools to generate fully specified kinetic models. Starting from proteomic measurements, FRENDA assembles a reaction network, assigns kinetic rate laws, and estimates missing parameters, producing a simulation-ready model (Fig. 1).

**Figure 1.**
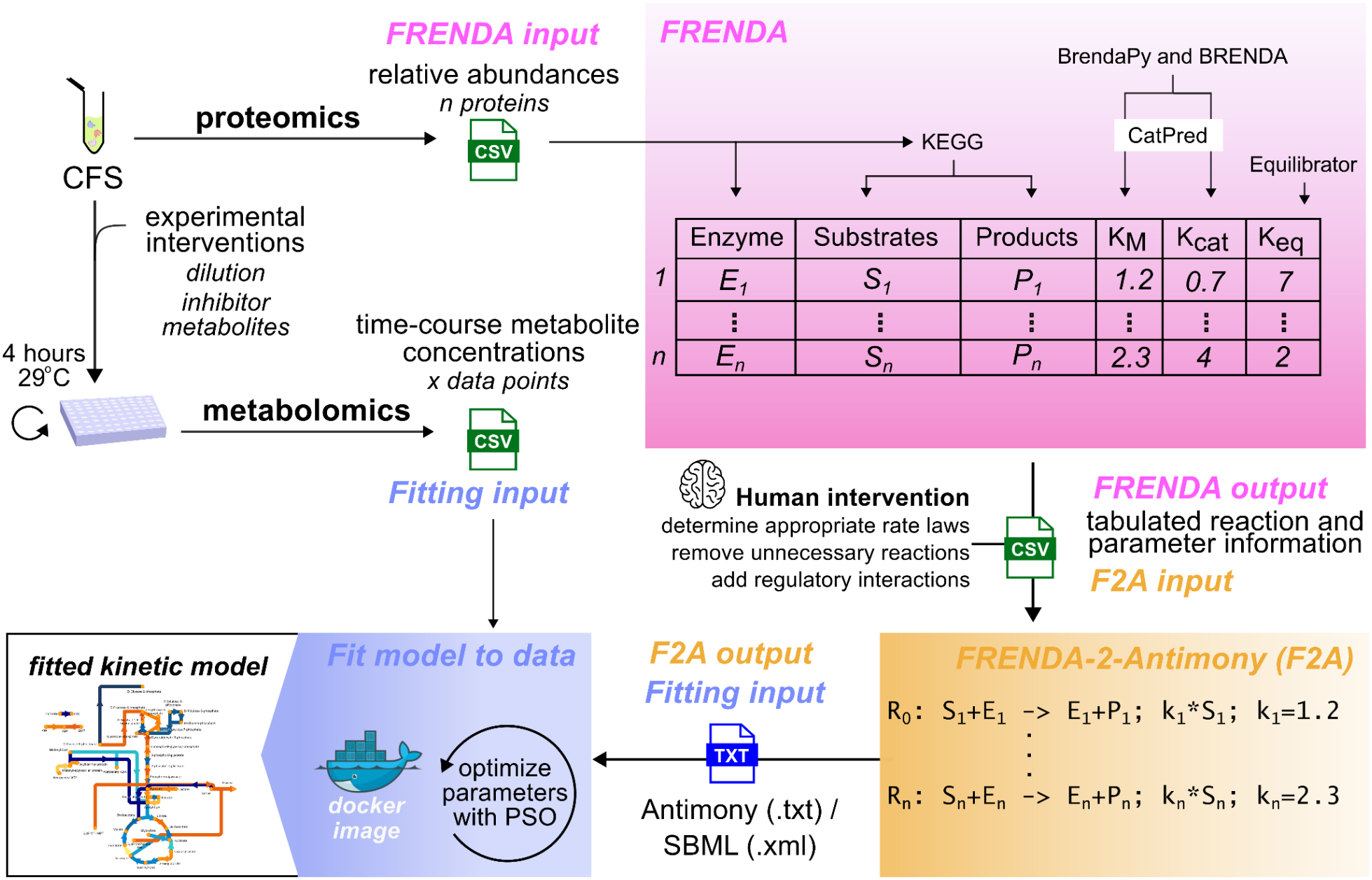
Workflow of using developed tools FRENDA and F2A to parameterize and fit a kinetic metabolic model.

The pipeline outputs a human-readable representation of the metabolic network, including reactions, metabolites, and associated parameters, which can be readily converted into SBML for simulation. This design allows users to inspect and modify model assumptions, such as reaction inclusion or regulatory interactions, prior to simulation.

#### 3.1.2 Application of FRENDA to construct a cell-free metabolic model

We used FRENDA to assemble a kinetic cell-free model, iMC057, based on the proteomic analysis of cell-free lysate prepared from *E. coli* BL21 Rosetta2 grown aerobically with glucose as a carbon source (Garamella et al., 2016; Garenne et al., 2019). To reduce model complexity, we included only the primary reaction associated with each enzyme. The resulting model contains 57 enzymes catalyzing 57 reactions and includes 502 parameters (Fig. 2). Model construction required approximately 40 minutes, primarily due to database queries; subsequent builds using cached data were completed in minutes. Known inhibitory interactions and missing information were manually incorporated following initial model generation.

**Figure 2.**
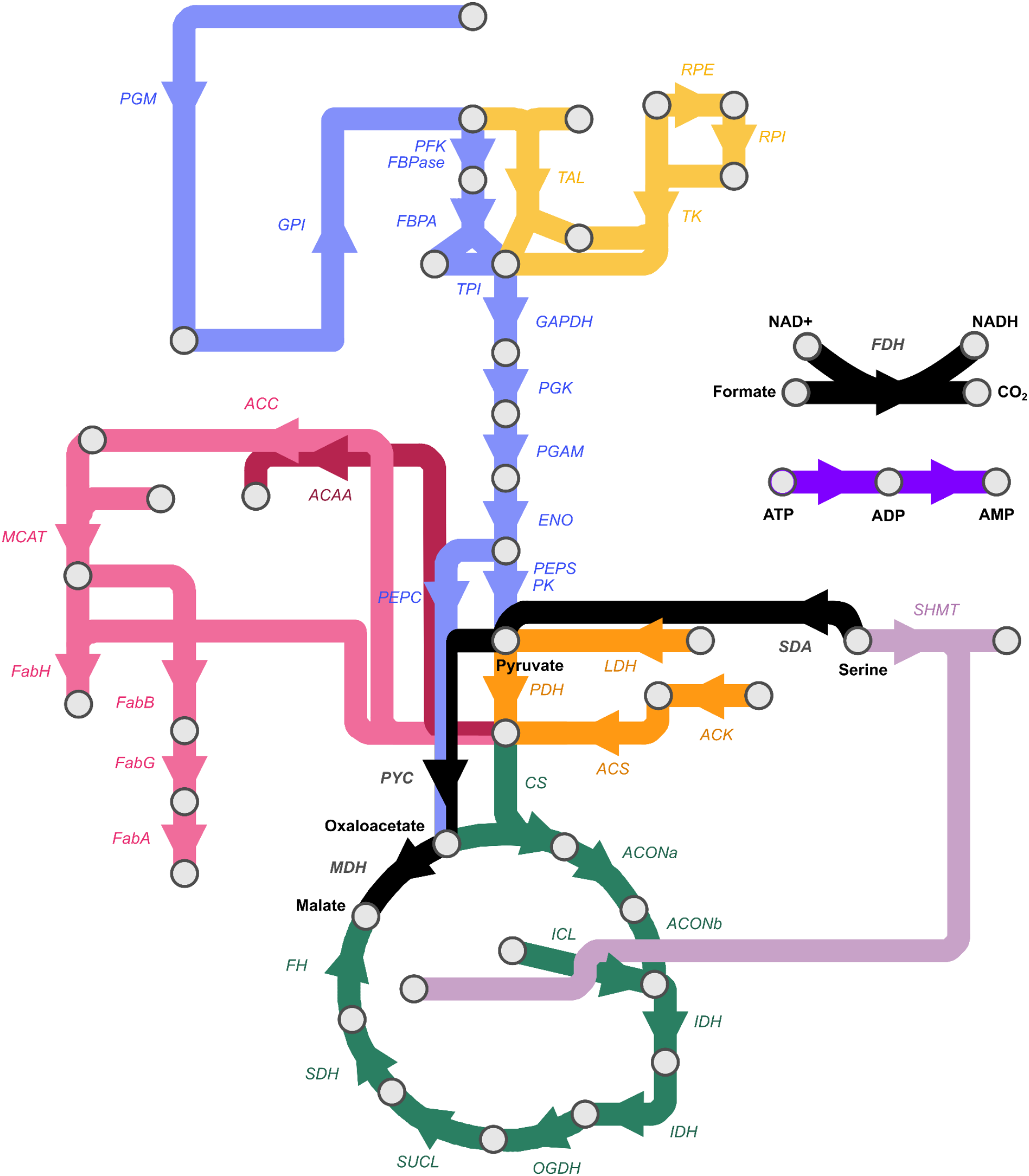
Metabolic map of crude lysate endogenous metabolism colored by biosynthetic modules. Green: TCA cycle; light blue: glycolysis/gluconeogenesis; yellow: pentose phosphate pathway (PPP), pink: fatty acid biosynthesis; magenta: fatty acid degradation; orange: pyruvate *metabolism; light purple: glycine and serine metabolism; indigo: regeneration reactions; black: heterologous bioproduction pathway*.

#### 3.1.3 Initial model performance motivates parameter optimization

We evaluated the preliminary cell-free model using experimental data collected in a previous study (Cardiff et al., 2025) and additional data collected across multiple perturbation conditions. In total, this dataset contained 19 different metabolites across 48 experiments, corresponding to 737 data points (Fig. 3A). Full details of the training data are available in Supplementary Tables S1 and S2. We assessed model performance using the weighted root mean square error (RMSE). The initial model did not accurately reproduce metabolite dynamics (Gray bars in Fig. 3G), reflecting uncertainty in predicted kinetic parameters and initial metabolite concentrations. This discrepancy motivated the use of global optimization to refine model parameters.

**Figure 3.**
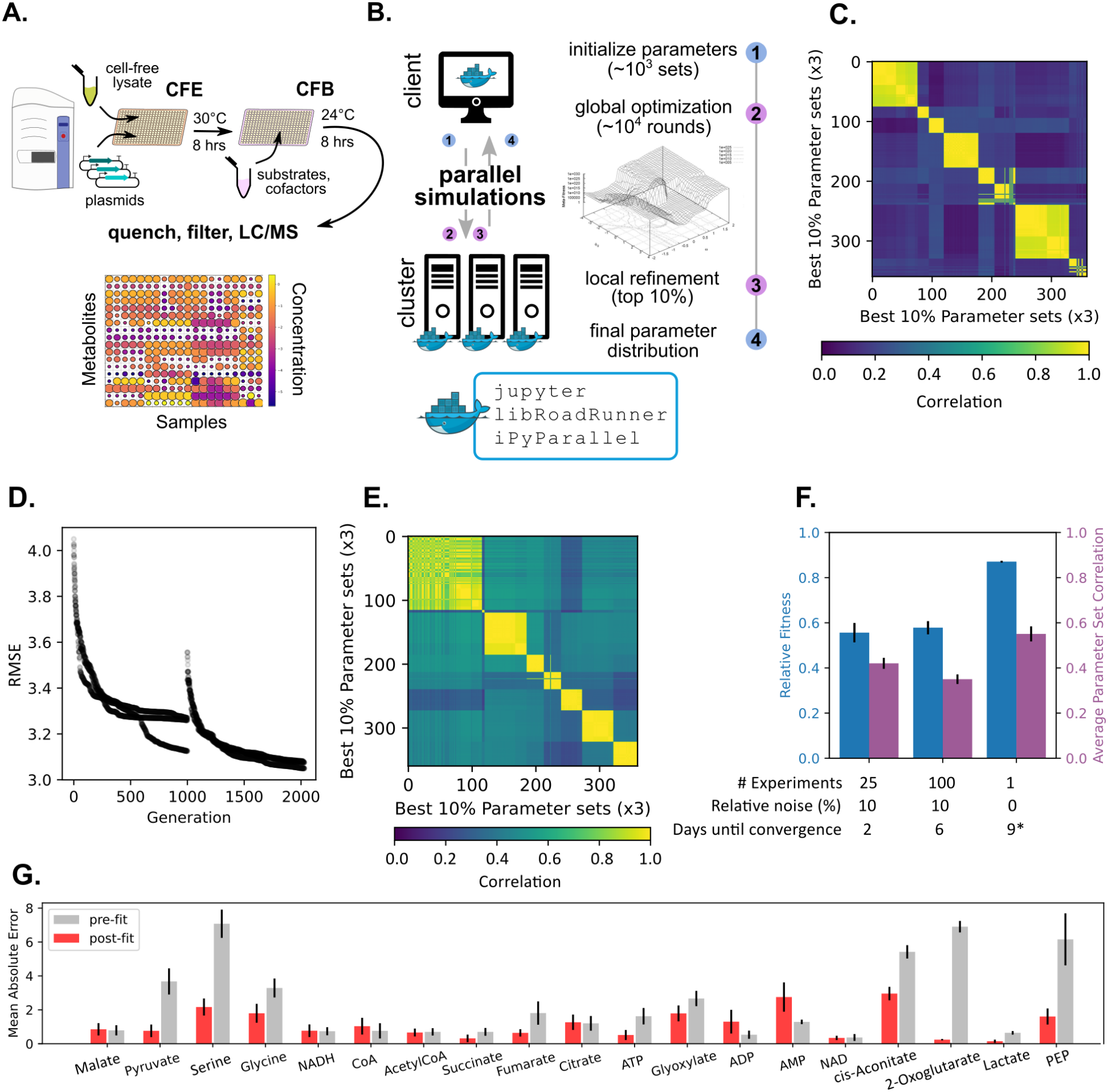
Results of fitting and parameter analysis. (A) We used the Echo to assemble cell-free reactions with varying interventions, such as spiked metabolites and enzyme inhibitors. To sample at different timepoints, we had replicate reactions we quenched throughout the length of the reaction. Cell-free reactions were filtered and run through LC/MS for quantification. (B) We used parallel computing to distribute the model and data across compute nodes for faster optimization convergence. (C) Correlation matrix of the best 10% parameter sets found through global optimization after 1,000 generations of fitting. (D) RMSE of triplicates for the first 1,000 generations and the following, re-initialized 1,000 generations. (E) Correlation matrix of the best 10% parameter sets found through global optimization after the full 2,000 generations of fitting. (F) Relative fitness and parameter set correlation of synthetic datasets. The same preliminary model was fit to each of the three different datasets for 1,000 generations, though the time taken to reach convergence varied between datasets. The “perfect” training data (1 experiment, 0% noise) did not converge, though 1,000 generations took 9 days. (G) Average metabolite absolute error before and after fitting the model to experimental data.

#### 3.1.4 Model fitting to metabolomics data with parallel particle–swarm optimization

To fit the model to experimental LC-MS metabolomics data, we implemented a parallel PSO framework that enables efficient exploration of high-dimensional parameter space (Fig. 3B). This approach leveraged distributed computing to evaluate large populations of candidate parameter sets simultaneously.

Following optimization, the model showed improved agreement with experimental data across most metabolites. However, consistent with the underdetermined nature of large kinetic systems, multiple parameter sets yielded comparable fits.

#### 3.1.5 Analyzing parameter space and model fits

Analysis of the top-performing parameter sets revealed multiple distinct clusters in parameter space. The top 10% of solutions grouped into seven clusters with high internal correlation, indicating that the optimization converged to several alternative solutions with comparable predictive performance (Fig. 3C). However, these clusters also exhibited substantial variability, suggesting that the initial optimization had not sufficiently constrained the parameter space.

To further refine the parameter estimates, we performed a second round of optimization in which the particle swarm was reinitialized using the best-performing parameter sets from the first 1,000 generations (Fig. 3D). Tracking the weighted RMSE across triplicate runs showed that the initial optimization reduced error but retained substantial variability across runs. Reinitialization led to further RMSE reduction and improved consistency over an additional 1,000 generations, indicating enhanced convergence of the swarm.

Analysis of the resulting parameter sets after the full 2,000 generations revealed a more structured parameter space (Fig. 3E). While multiple clusters persisted, correlations among top-performing solutions increased relative to the initial optimization, indicating partial consolidation of the solution space. Nonetheless, distinct clusters remained, consistent with the presence of multiple parameter regimes capable of reproducing the observed data.

To assess whether this behavior was due to insufficient data, we conducted computational experiments using synthetic datasets of varying size and quality (Supplementary Methods S1, Fig. S1). Increasing the number of experimental conditions reduced parameter variability and improved fit quality but did not eliminate the presence of multiple solution clusters. Even under idealized conditions with dense, noise-free data, convergence to a unique global solution was not observed within practical computational limits (Fig. 3F).

Given the persistence of multiple acceptable solutions, we focused on identifying parameter sets consistent with key experimental behaviors. Sequential filtering based on experimentally observed trends reduced the candidate set from 3,600 to 108 parameter sets. These filtering steps prioritized reproduction of core metabolic responses, including inhibitor effects, cofactor dynamics, and coupling between pathway intermediates. The resulting subset represents a constrained parameter space that captures the dominant behaviors of the system while acknowledging underlying uncertainty.

Following parameter refinement, the model more accurately recapitulated metabolite dynamics across conditions. Most metabolites exhibited reduced prediction error relative to the initial parameterization, although some highly connected metabolites (e.g., CoA and adenine nucleotides) remained challenging to predict, likely reflecting missing regulatory interactions or network incompleteness (Fig. 3G). Subsequent analyses used a single representative parameter set (index = 60) from the largest identified cluster, with parameter uncertainty in downstream simulations represented by Monte Carlo perturbation of the fitted kinetic parameters around this set (Section 2.6) rather than by the spread across cluster members.

### 3.2 Analysis of endogenous metabolic flux in crude lysate

With a kinetic model that sufficiently captures experimental responses to chemical and physical interventions, we next used it to interrogate the endogenous metabolic behavior of the system. Specifically, we analyzed flux through individual reactions and cumulative flux across biosynthetic modules, identified potential metabolic sinks, and evaluated the system-level effects of lysate dilution, an intervention that simultaneously lowers endogenous enzyme activity and minimizes lysate usage (Cardiff et al., 2025).

#### 3.2.1 Dynamic changes in endogenous flux activity

The computational model revealed substantial endogenous metabolic activity within the *E. coli*-based transcription–translation (TXTL) system, with flux declining rapidly over the first four hours of reaction (Fig. 4A). This temporal trend is consistent with known limitations of cell-free systems, in which both endogenous and heterologously expressed protein activity often plateau after approximately four hours (Cardiff et al., 2025). The rapid decline in endogenous flux likely reflects substrate depletion, cofactor imbalance, and the absence of active regulatory mechanisms that maintain metabolic homeostasis in living cells.

**Figure 4.**
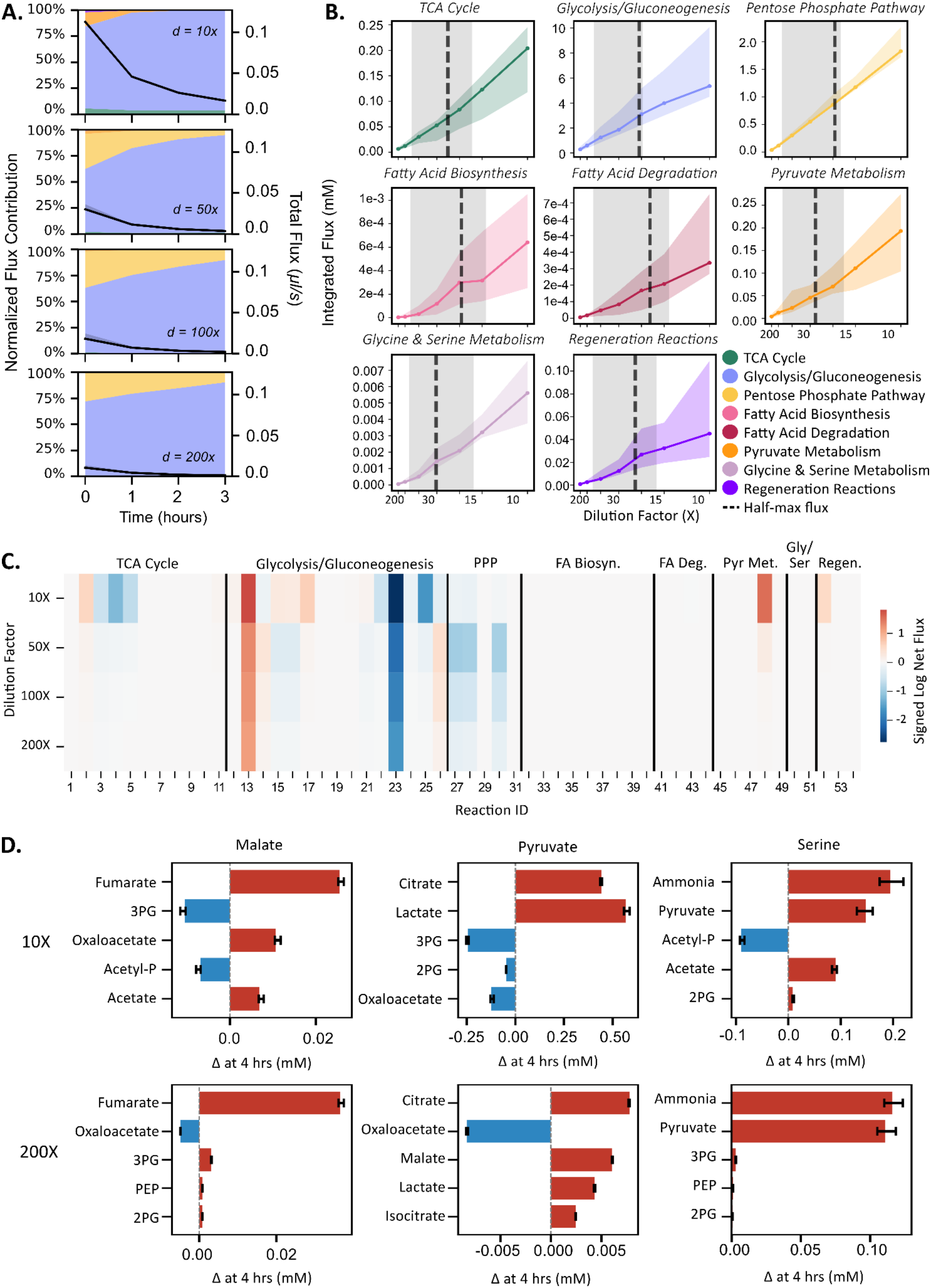
Analysis of the endogenous metabolism of crude lysate. (A) Summed fluxes of all reactions in a biosynthetic module integrated over the course of a 4-h reaction. Summed fluxes are normalized to the number of reactions in a given module. Black lines correspond to the total magnitude of integrated fluxes for the system as a whole at that dilution. The colors of biosynthetic modules correspond to the legend in panel 4B. (B) Integrated summed fluxes by module as a function of dilution factor. (C) Net flux of individual reactions across different dilution factors. Values are represented as the signed logarithm of the magnitude of the integrated reaction flux to visualize fluxes spanning several orders of magnitude. The transformed values are displayed as a diverging heatmap centered at zero. Black vertical lines separate reactions in different biosynthetic modules. Reaction ID labels correspond to KEGG IDs listed in Supplementary Table S3. (D) Top metabolites displaying the largest difference in endpoint concentration relative to baseline, empty TXTL when spiked with different metabolites (malate, left; pyruvate, center; serine, right). Metabolites were ranked by maximum absolute endpoint Δ concentration, and the five metabolites with the largest endpoint Δ are shown. Red bars indicate greater accumulation over the course of 4 h than in the corresponding no-spike control, whereas blue bars indicate lower accumulation.

One advantage of cell-free lysate systems is the expanded set of control mechanisms available beyond genetic regulation (Claassens et al., 2019; Karim et al., 2018). For instance, lysate dilution can reduce endogenous metabolic activity and has been shown to improve product yield in some contexts (Cardiff et al., 2025; Chowdhury et al., 2024). To investigate the effects of dilution on pathway dynamics, we simulated progressive lysate dilution by proportionally scaling the concentrations of all endogenous enzymes and metabolites. This approach mimics experimental protocols in which lysate is diluted with buffer to reduce background metabolic activity. Dilution produced a dose-dependent reduction in maximum metabolic flux, with the 200-fold dilution condition showing minimal residual endogenous activity (Fig. 4A). These results are consistent with experimental observations (Cardiff et al., 2025; Chowdhury et al., 2024), and indicate that highly diluted lysates should reduce confounding interactions between endogenous metabolism and engineered pathways.

#### 3.2.2 Metabolic module redistribution across dilution conditions

The model also predicted reorganization of pathway utilization as the TXTL system was diluted (Fig. 4A). Glycolysis/gluconeogenesis dominated flux in the undiluted condition, with particularly high activity in the first hour. Pyruvate metabolism was also active during this initial period, consistent with conversion of glycolytic end products. Although lower in magnitude, TCA cycle enzymes maintained activity throughout the four hour simulation. These observations are consistent with proteomic analyses showing that the enzymes from these central metabolic pathways are abundant in log-phase *E. coli* (Garenne et al., 2019).

As dilution increased, the relative contribution of the pentose phosphate pathway (PPP) increased. At undilute conditions, the model predicts very little activity from the PPP, but at 50-fold dilutions and higher, the model predicts that the PPP module accounts for approximately one quarter of the flux partitioning. This redistribution suggests that dilution does not simply reduce endogenous metabolic activity uniformly, but also changes the relative utilization of central carbon pathways.

#### 3.2.3 Differential sensitivity of metabolic modules to dilution

Separating dilution-dependent flux by module showed that median half-maximal flux was reached across dilution factors ranging from 18-fold to 30-fold across the eight modules analyzed (Fig. 4B), with glycine & serine metabolism and pyruvate metabolism reaching half-maximal flux at the most dilute conditions and fatty acid degradation (β-oxidation) at the least dilute conditions among the modules tested. Modules also differed substantially in how sensitive their predicted flux was to the underlying kinetic parameter uncertainty: fatty acid biosynthesis showed the widest relative dispersion (interquartile range/median averaging ∼2.3 across dilution factors), while the pentose phosphate pathway was comparatively insensitive to this uncertainty (∼0.4, the narrowest of any module). This difference suggests that flux through some modules is governed largely by their own enzyme kinetics, which remain loosely constrained by the fitted parameter set, whereas flux through others is set more by shared upstream substrate or cofactor availability and is therefore more robust to kinetic parameter uncertainty. Together, these results indicate that both a module’s sensitivity to dilution and the confidence with which its flux can be predicted vary considerably across the network. These differences have practical implications for pathway engineering: heterologous pathways may interact with endogenous metabolism differently depending on lysate dilution.

#### 3.2.4 Reaction-level analysis reveals complex metabolic reprogramming

To gain mechanistic insight into the pathway-level observations, we examined the effects of dilution on specific reactions. Most reactions show the expected decrease in flux with dilution, but several PPP reactions exhibit a non-monotonic response, with flux initially increasing from 10-fold to 50-fold dilution before declining at 100-fold and 200-fold (Fig. 4C). This counterintuitive behavior suggests that moderate dilution may relieve product inhibition, alter substrate-product ratios, or shift the balance between forward and reverse reaction rates in ways that transiently favor PPP flux.

Several glycolysis/gluconeogenesis reactions also exhibited changes in directionality as the system became more dilute. For example, Fructose-1,6-bisphosphatase (*FBP1*) catalyzes conversion of fructose-1,6-bisphosphate to fructose-6-phosphate in gluconeogenesis, whereas phosphofructokinase (*PFK*) catalyzes the reverse reaction in glycolysis. The model predicted that, under less dilute conditions, *FBP1* operated with minimal flux in the direction of fructose-1,6-bisphosphate production, opposite its typical gluconeogenic function. At 50-fold dilution, however, *FBP1* switched toward forward flux, producing fructose-6-phosphate. In cells, flux through this branch point is regulated by fructose-2,6-bisphosphate, which activates *PFK* and inhibits *FBP1*. In the cell-free context, dilution changes substrate, product, and allosteric regulator concentrations, thereby altering reaction thermodynamics and enzyme saturation. The absence of ATP regeneration systems in TXTL likely contributes to this unconventional behavior. This shift toward apparent gluconeogenic flux at intermediate dilutions likely reflects dilution-driven redistribution of metabolite and cofactor concentrations rather than the imposition of canonical regulatory mechanisms.

#### 3.2.5 Metabolic responses to exogenous substrate addition

Exogenous metabolite addition of malate, pyruvate, or serine, produced distinct, context-dependent responses that differed between undiluted and diluted lysate conditions (Fig. 4D). For each spike-in experiment, we compared final metabolite concentrations to the unperturbed baseline to identify metabolic sinks and assess how flux distribution shifted in response to the supplied substrate. This analysis can reveal endogenous reactions or pathways that compete with engineered systems, as well as metabolic entry points where heterologous pathways may synergize with the native lysate network.

Malate supplementation drove accumulation of fumarate under both dilution conditions, consistent with forward flux through fumarate hydratase. However, malate had opposite effects on oxaloacetate accumulation depending on dilution: oxaloacetate increased in undilute TXTL but decreased in dilute TXTL. This result suggests that malate can be efficiently converted to oxaloacetate by *Mdh* in undiluted lysate, whereas in diluted lysate systems, oxaloacetate production may be limited by reduced enzyme activity or offset by consumption through competing reactions.

Pyruvate supplementation decreased oxaloacetate accumulation in both conditions and increased citrate and lactate accumulation. This response is consistent with pyruvate being consumed through multiple competing pathways, including conversion to acetyl-CoA by pyruvate dehydrogenase and reduction to lactate by lactate dehydrogenase. Acetyl-CoA can then condense with oxaloacetate to form citrate, providing a potential explanation for the increase in citrate concomitant with decreased oxaloacetate.

Serine supplementation increased both ammonia and pyruvate production. Amino acid metabolism is known to be retained in cell-free systems, with amino acid catabolism feeding into central metabolism (Michel-Reydellet et al., 2004). Serine can be converted to pyruvate through *Sds*, releasing ammonia, which explains the coordinated increase in both metabolites.

Together, these results indicate that endogenous metabolism in TXTL systems responds dynamically to exogenous metabolite addition and that these responses vary with dilution. Such condition-dependent flux redistribution is important to consider when designing engineered pathways that interface with central metabolism.

### 3.3 Modeling heterologous malate biosynthesis

#### 3.3.1 Modeling a carbon-conserving heterologous pathway in crude lysate

We next used the model to analyze a heterologous carbon-conserving pathway expressed in crude lysate that directly interfaces with central metabolism. This pathway, originally prototyped by Cardiff et al., 2025, converts serine to malate through a reductive TCA (rTCA)-based route (Fig. 5A). The heterologous enzymes included *Sds* (serine deaminase; converts serine to pyruvate), *Pyc* (pyruvate carboxylase; converts pyruvate to oxaloacetate while incorporating one CO₂ equivalent), and *Mdh* (malate dehydrogenase; converts oxaloacetate to malate using NADH as a cofactor). *Fdh* (formate dehydrogenase) was co-expressed to regenerate NADH and drive the *Mdh* equilibrium toward malate formation (Partipilo et al., 2023). To divert flux away from the endogenous, carbon-releasing oxidative TCA cycle, hydroxycitrate was also included with the goal of reducing flux into citrate synthesis (Schlachter et al., 2019).

**Figure 5.**
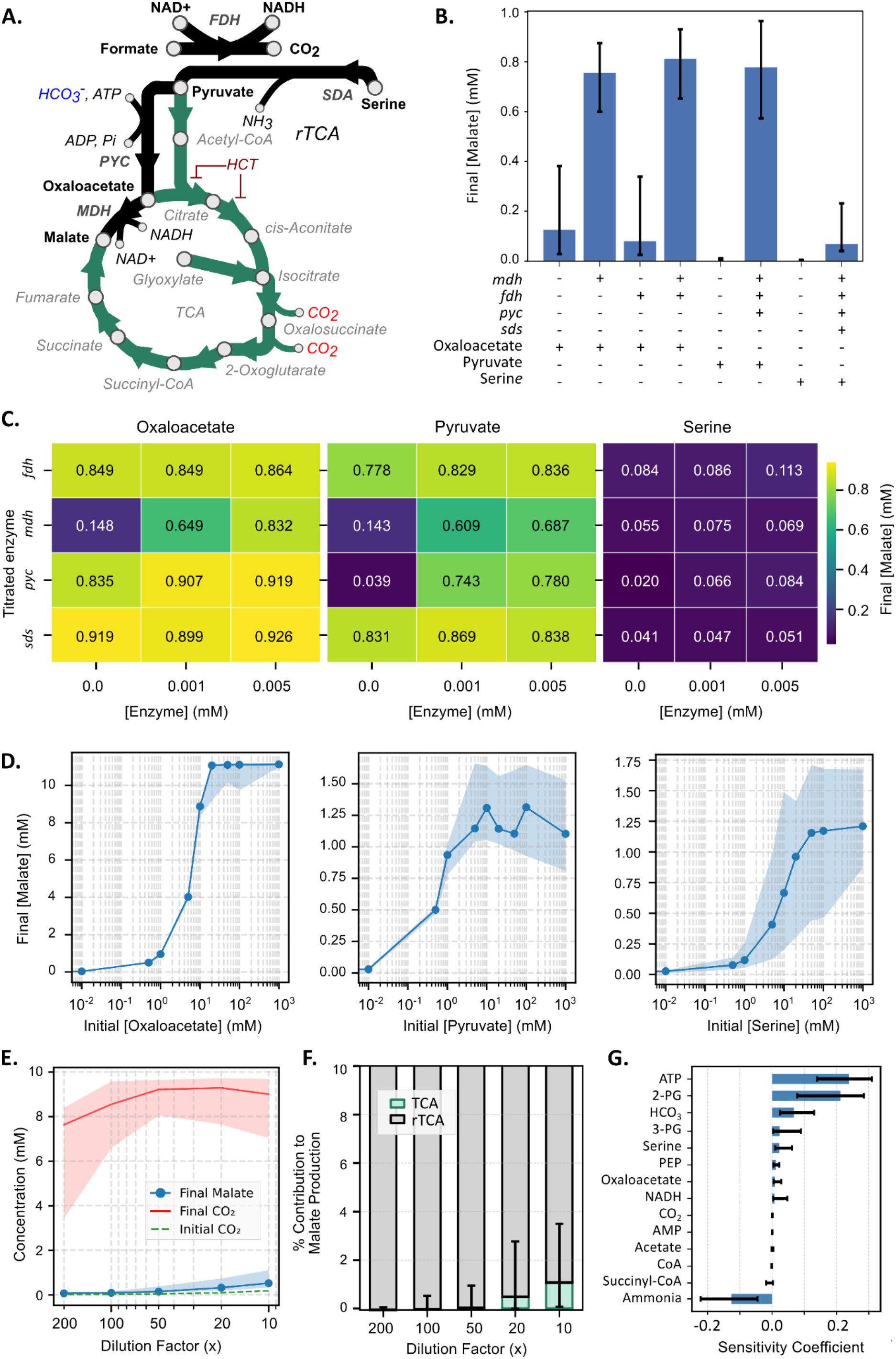
Analysis of the heterologous metabolism of crude lysate. (A) Diagram of the introduced heterologous pathway (*black*) and its interactions with central metabolism (*green*). (B) Final L-malate concentrations after 4 h of biosynthesis under varying combinations of expressed enzymes and starting substrates. (C) Final L-malate concentrations after 4 h of biosynthesis across enzyme titrations and starting substrates. Enzymes not being titrated were simulated at 0.001 mM. Results are displayed as annotated heatmaps (enzyme × concentration) with a common color scale across substrate contexts. (D) Final L-malate concentrations after 4 h of biosynthesis across titrations of different starting substrates. Under all conditions, all four heterologous enzymes were expressed and all other cofactors were included at their standard concentrations. Final L-malate concentration is plotted against initial substrate concentration on a semi-logarithmic axis. (E) Final concentrations of L-malate and CO₂ after 4 h of biosynthesis across different dilution factors. (F) Relative contributions of the endogenous forward TCA cycle and the engineered rTCA pathway to malate production across dilution factors. Bars represent the percentage of total integrated flux contributed by each pathway rather than absolute flux magnitude. (G) Metabolites with the largest metabolite sensitivity coefficients for the final L-malate concentration in the presence of the engineered pathway at a 200× dilution factor. Metabolites with |C| < 10⁻³ were excluded from visualization. Results are displayed as a horizontal bar chart ranked by coefficient magnitude.

Simulating the experimental conditions described by Cardiff et al., 2025, the model qualitatively reproduced several key behaviors observed *in vitro* (Fig. 5B). In particular, malate production increased when the starting substrate was closer to the end product: higher when starting from oxaloacetate or pyruvate, and lower from serine. The model also captured the expected redistribution of carbon between competing pathways. Consistent with the experimental results, increasing lysate dilution suppressed endogenous TCA flux, increased the relative contribution of the heterologous rTCA route, and reduced total CO₂ production (Figs. 5E–F).

However, the model did not fully recapitulate the experimentally observed effects of *Fdh* or the hydroxycitrate inhibitor. In the case of *Fdh*, experimental data showed that NADH regeneration was important for maintaining malate accumulation, but the computational model predicted only minor effects, likely because endogenous NADH consumption was not fully captured. Similarly, although Cardiff et al. found that hydroxycitrate reduced oxidative TCA flux and improved pathway-dependent malate production, the model predicted only a slight reduction in TCA flux under hydroxycitrate supplementation. These discrepancies likely reflect limits in model granularity and the difficulty of constraining interconnected endogenous reactions with sparse experimental data. Nonetheless, the model captured the major carbon flux trends within the heterologous pathway and provided a foundation for quantitative analysis of the engineered system.

We then used the model to search the enzyme-expression design space for regimes predicted to improve malate production. In multienzyme cell-free bioproduction systems, pathway output can depend strongly on enzyme stoichiometry, and prior work has shown that balancing pathway gene ratios can substantially affect product formation in CFE-based biocatalysts (Chowdhury et al., 2024). Following the experimental framework of Cardiff et al., we simulated variation in DNA template levels, and therefore enzyme concentrations, for the heterologous pathway enzymes and evaluated the resulting malate yield across different starting substrates (Fig. 5C). When starting from oxaloacetate, *Mdh* concentration had the largest effect on final malate levels. When starting from pyruvate, both *Pyc* and *Mdh* influenced production, although removal of *Pyc* was the most detrimental. When starting from serine, even large changes in *Sds* concentration had comparatively minor effects, while *Pyc* again exerted stronger control over product formation. Across substrates, *Mdh* and *Pyc* consistently emerged as the most influential enzymes for improving malate yield. These results illustrate how kinetic modeling can help prioritize enzyme-expression regimes for experimental testing by identifying pathway steps most likely to control product formation.

We next used the model to systematically explore how substrate availability affects malate yield. Substrate and metabolite concentrations are often directly adjustable in cell-free systems, making them important design variables for improving pathway performance and evaluating process-relevant tradeoffs. In this analysis, we held heterologous enzyme concentrations constant and simulated malate production from three starting substrates, oxaloacetate, pyruvate, and serine, with initial substrate concentrations spanning five orders of magnitude (Fig. 5D). The model predicted maximum malate titers of approximately 11.1 mM from oxaloacetate (plateauing by 20 mM substrate), approximately 1.2 mM from pyruvate (peaking at 10 mM substrate before declining modestly at higher loading), and approximately 1.0 mM from serine (still increasing gradually even at 1000 mM, the highest concentration tested). The simulations also revealed a narrow range in which a modest increase in substrate concentration produced a disproportionately large increase in malate accumulation: a twofold increase in oxaloacetate (5 to 10 mM) increased predicted malate production approximately 2.2-fold. Pyruvate showed a distinct pattern, reaching roughly three-quarters of its eventual peak malate titer already at 1 mM substrate, indicating a much lower effective saturation threshold than oxaloacetate or serine. At approximately half-maximal malate production for each substrate, predicted substrate-to-product conversion efficiency was highest for pyruvate (approximately 94% at 0.5 mM) and oxaloacetate (approximately 80% at 5 mM), and substantially lower for serine (approximately 5% at 10 mM). This finding is consistent with serine’s more upstream, multi-step entry point requiring disproportionately more substrate to achieve comparable malate output. Model-based substrate titration therefore provides a quantitative basis for evaluating tradeoffs among product yield, substrate loading, and process design.

#### 3.3.2 Metabolites influencing malate production in the cell-free system

Building on substrate-level analysis, we next examined how metabolite and cofactor concentrations influence predicted malate production. Because these concentrations can often be directly tuned *in vitro*, they represent an additional design layer for improving cell-free biocatalyst performance. To quantify their impact, we performed a metabolic control analysis (MCA)-inspired approach to identify metabolites with the strongest influence on final malate concentration (Wildermuth, 2000). For each metabolite, we perturbed its initial concentration by ±100-fold and computed the corresponding change in final malate levels to derive a metabolite sensitivity coefficient (Fig. 5G).

Metabolites with the largest positive metabolite sensitivity coefficients, defined as those whose elevation increased final malate titers, included ATP, the glycolytic intermediates 2-phosphoglycerate (2-PG) and 3-phosphoglycerate (3-PG), bicarbonate (HCO_3_), and serine. These trends are consistent with the specific enzymatic architecture of the engineered rTCA route rather than a generic precursor-availability effect: ATP and HCO_3_ are both direct co-substrates of *Pyc*, which carboxylates pyruvate to oxaloacetate, so elevating either directly increases flux into the oxaloacetate pool that feeds *Mdh*-catalyzed reductive malate formation. Serine is the substrate of *Sds*, the first committed step of the engineered pathway, so increased serine availability directly increases the supply of pyruvate feeding into *Pyc* and, downstream, into malate production. 2-PG and 3-PG sit immediately upstream of pyruvate in glycolysis; elevating either likely increases flux through the lower glycolytic steps that regenerate both pyruvate and ATP via substrate-level phosphorylation, reinforcing the same *Pyc*-dependent route to oxaloacetate and malate.

In contrast, ammonia showed by far the most negative metabolite sensitivity coefficient of any tracked metabolite, with a substantially larger magnitude than any other species analyzed. Ammonia is a direct product of the *Sds* reaction; its accumulation is therefore consistent with product inhibition or an unfavorable shift in reaction thermodynamics at this first step of the engineered pathway, throttling pyruvate supply to the downstream *Pyc*- and *Mdh*-catalyzed steps that produce malate.

Altogether, this analysis highlights how metabolite levels can exert substantial and sometimes non-intuitive control over pathway behavior in cell-free lysates. Identifying these control points provides a model-guided basis for targeted supplementation, cofactor balancing, and process design strategies that can improve product yields while reducing the need for exhaustive empirical screening (Ekas et al., 2024).

### 3.4 LLM-guided investigation of a mechanistic metabolic model

#### 3.4.1 LLM interrogation of kinetic models recapitulates established design principles

Large language models (LLMs) offer a potential interface for combining biochemical reasoning, prior knowledge, and executable computational models to investigate complex biological systems (Azam et al., 2024; Dip et al., 2026; Luo et al., 2026; Tewari et al., 2026). The analyses described above systematically explored predefined classes of interventions, including enzyme levels, substrate concentrations, and metabolite availability. An LLM-guided workflow could complement these approaches by reasoning over a complex and multi-dimensional design space, using mechanistic simulations to evaluate candidate strategies, and revising its recommendations in response to model outputs. We therefore used a code-capable LLM to explore the design space for lysate-based metabolic engineering through biochemical reasoning and direct interrogation of the fitted kinetic model (Fig. 6A).

**Figure 6.**
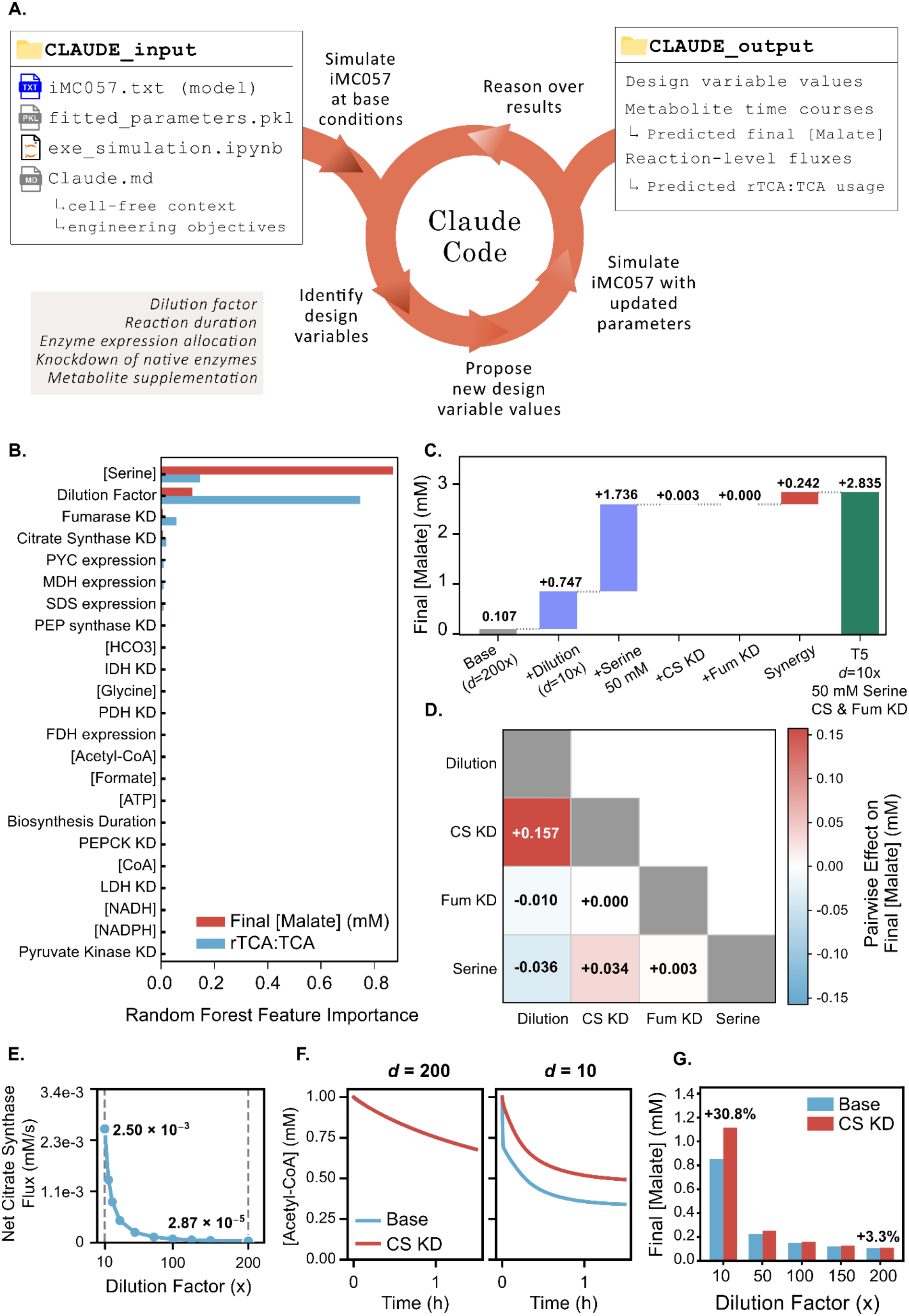
LLM-guided malate bioproduction campaign and investigation of optimization targets. (A) A code-capable LLM was equipped with the parameterized iMC057 Antimony model, experimentally fitted kinetic parameter sets, cell-free system documentation, exemplar code to adjust model parameters and perform simulations, and a markdown file containing relevant context, baseline operating conditions, and engineering objectives: improving final malate titer and increasing flux through the reductive TCA (rTCA) pathway relative to the endogenous TCA pathway. The LLM first executed the kinetic model under baseline conditions. It then identified tunable design variables, proposed interventions, and wrote scripts to simulate the proposed configurations. The LLM iteratively analyzed malate production and carbon-routing objectives and revised subsequent analyses based on simulated outcomes. The workflow generated design variable settings, time-course metabolite trajectories, pathway flux-ratio (rTCA:TCA usage) metrics, and reaction- and module-level fluxes for downstream feature, interaction, and mechanistic analyses. (B) Random forest feature importance for predicting malate titer across the design space. (C) Effects of individual perturbations from T5 design on malate titer and their inferred contributions to synergistic improvement. (D) Effects of pairwise perturbation combinations on malate titer. (E) Simulated flux through citrate synthase across lysate dilution factors. (F) Simulated acetyl-CoA kinetics at 200x and 10x lysate dilution with and without 99% citrate synthase knockdown. (G) Effect of citrate synthase knockdown on final malate titer across lysate dilution factors.

We first evaluated whether a code-capable LLM could accurately execute and interrogate the kinetic model through natural-language instructions. By running simulations on iMC057, Claude Code reproduced the numerical results of previously performed simulations and identified operating conditions consistent with those obtained through manual analysis for maximizing both malate production and routing through the heterologous rTCA pathway (Supplementary Fig. S2). Across a campaign of *n* = 100 LLM-proposed designs (Supplementary Table S4) varying dilution, enzyme expression, native-enzyme knockdowns, and metabolite supplementation, random forest analysis identified serine supplementation as the dominant predictor of final malate titer (87.0% feature importance) and dilution as the dominant predictor of rTCA ratio (74.7%) (Fig. 6B). For malate titer, dilution contributed 11.6% and all other variables less than 1% each; for rTCA ratio, serine supplementation contributed 14.6%, fumarate knockdown 5.8%, citrate synthase knockdown 2.0%, and increased *Pyc* expression 1.0%.

During scouting of the design space, the LLM proposed a sequence of increasingly sophisticated intervention strategies (Table 1), progressing from dilution alone to combinations of dilution, native enzyme knockdown, and substrate supplementation. The highest-performing design combined reduced lysate dilution (*d* = 10), near-complete knockdown of citrate synthase and fumarase, and 50 mM serine supplementation, increasing simulated malate production from 0.109 mM under baseline conditions to 2.835 mM, representing a 26-fold improvement.

**Table 1.** Claude Code-generated staged designs for improving malate bioproduction. The designs represent progressively combined interventions to the base-case model, including lysate dilution, citrate synthase and fumarase knockdown, and serine supplementation. T1–T5 were evaluated for final malate titer, improvement relative to the base case, and the ratio of malate production through the reverse TCA (rTCA) versus native TCA pathway. For consistency of presentation, all concentration values are reported to three significant figures.

| Design | Intervention | Final [Malate] (mM) | Improvement upon base | rTCA:TCA |
|---|---|---|---|---|
| T0: Base (*d*=200) | - | 0.109 | - | 3,600,000:1 |
| T1 | Dilute to *d*=10 only | 0.844 | +672% | 37:1 |
| T2 | +CS/fumarase KD | 1.037 | +848% | 379:1 |
| T3 | +10 mM Serine | 1.685 | +1441% | 713:1 |
| T4 | *d*=25 instead of 10, same else | 1.119 | +925% | 24,091:1 |
| T5 | *d*=10, 99% KD of CS/fumarase, 50 mM Serine | 2.835 | +2492% | 16,735:1 |

To further probe the model, Claude Code was tasked with evaluating potential interactions between these interventions by designing and executing additional simulations. Combined intervention effects were compared against the expected additive effects of individual interventions to assess whether the interventions acted independently or synergistically. Summing the four single-lever contributions to the highest-performing design (dilution alone, citrate synthase knockdown alone, fumarase knockdown alone, and serine supplementation alone) predicted an additive malate titer of 2.487 mM, whereas the fully combined design reached 2.835 mM, a 9.7% synergistic excess over strict additivity (Fig. 6C). Decomposition of the total improvement demonstrated that most pairwise and higher-order interactions were negligible (Supplementary Fig. S3); however, the interaction between lysate dilution and citrate synthase knockdown accounted for an increase of 0.157 mM of final malate in design T5, approximately 65% of the total synergistic improvement (Fig. 6D). Examination of simulations across dilution factors indicates that citrate synthase knockdown functions as a conditional intervention. Under the baseline dilution (*d* = 200), the flux carried by citrate synthase is minimal, around 2.9 × 10⁻⁵ mM/s (Fig. 6E). Reducing dilution to *d* = 10 increases both heterologous and endogenous enzyme concentrations, under which citrate synthase carries substantially greater flux, an 87-fold increase to 2.5 × 10⁻³ mM/s, and becomes a significant competing sink for acetyl-CoA (Fig. 6F). At baseline dilution, the near complete knockdown (99% reduction) produces only a 3.3% increase in malate production, but at 10X dilution, the same knockdown of citrate synthase confers a 30.8% increase in final malate titer, a 9.4-fold larger benefit than at the baseline dilution, by redirecting carbon into the engineered pathway and explaining the strong synergistic interaction (Fig. 6G). This behavior illustrates a secondary bottleneck that is masked until the primary limitation imposed by lysate dilution is alleviated.

#### 3.4.2 Automated generation and evaluation of heterologous pathways

Having established that the workflow could faithfully interrogate the kinetic model, we next evaluated whether it could accelerate the early stages of pathway prototyping. Claude Code was tasked with identifying candidate substrates, proposing heterologous biosynthetic pathways, and invoking FRENDA to automatically construct the corresponding kinetic models (Fig. 7A). Thirty candidate pathways spanning ten chemically diverse substrates were generated and simulated under a common operating condition (*d* = 10, 4 h simulation) to enable direct comparison of pathway performance. The resulting library comprised three candidate routes for each of ten chemically diverse starting substrates (formate, pyruvate, S-lactate, glycerol, D-xylose, glucose, methanol, acetate, ethanol, and bicarbonate), spanning single-step conversions to pathways requiring five heterologous enzymes and targeting diverse small-molecule products, including organic acids, alcohols, amino acids, and polymer precursors. The designs spanned seven broad metabolic modules and varied substantially in their interaction with endogenous lysate metabolism, with some leveraging native enzymes to complete portions of the biosynthetic route while others remained largely orthogonal to the endogenous network (Fig. 7B).

**Figure 7.**
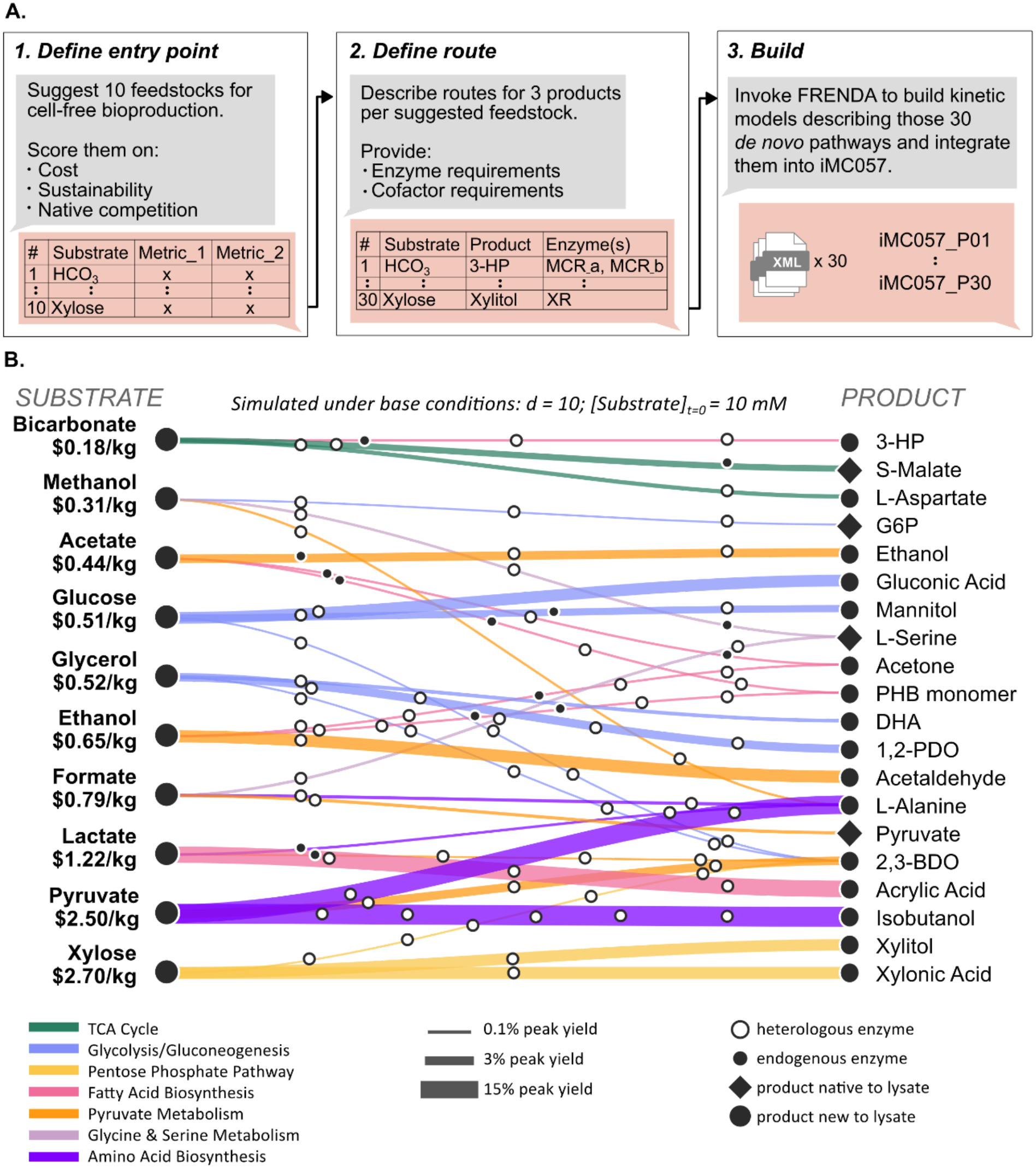
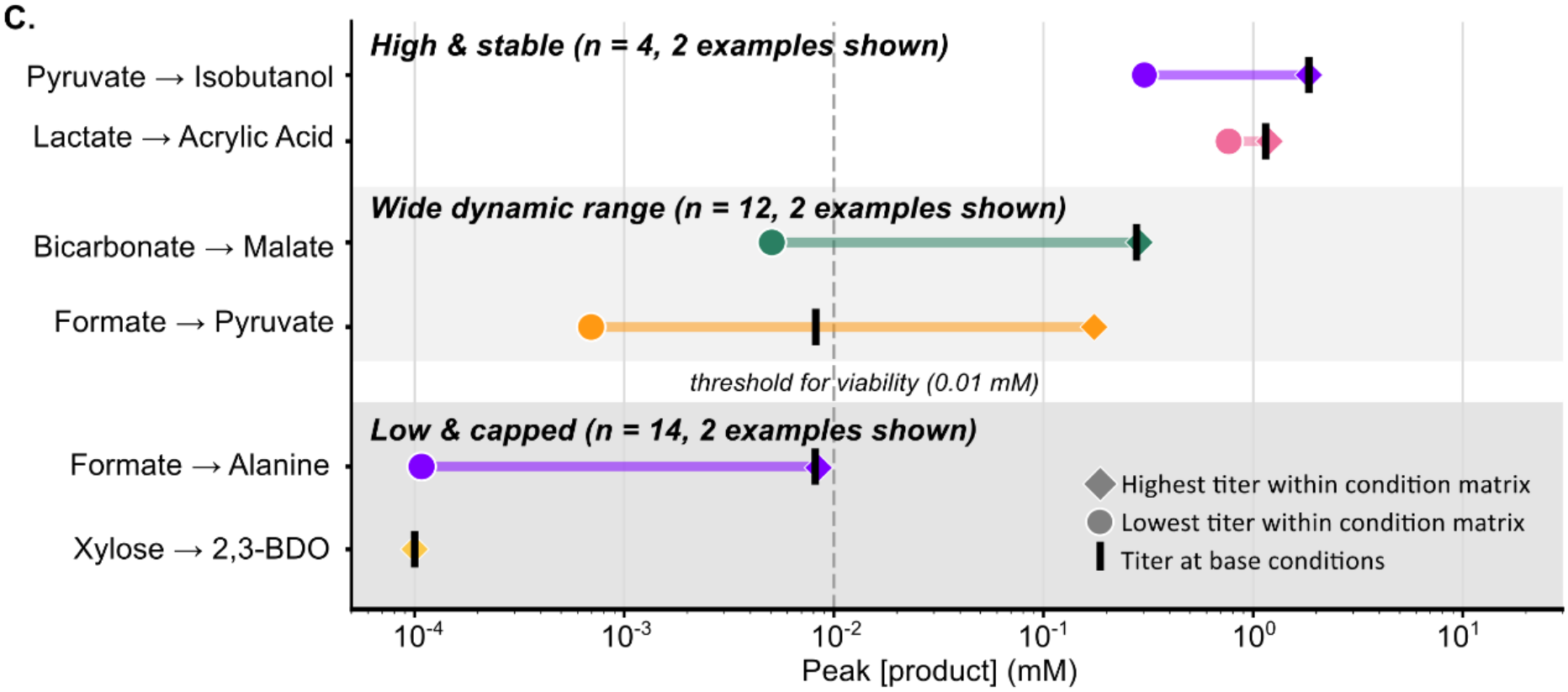
Design and simulated performance of 30 novel heterologous biosynthetic pathways. (A) The code-capable LLM was instructed to suggest 10 feedstocks and score them based on cost, sustainability, and native competition from endogenous lysate metabolism. It then generated three bioproduction routes for a commodity chemical from each feedstock, yielding 30 pathways in total. For each pathway, the LLM invoked FRENDA to retrieve or predict kinetic and thermodynamic parameters. F2A converted each pathway specification into an executable Antimony/SBML model embedded within the common iMC057 lysate background. Each model was simulated under baseline conditions (*d* = 10; 10 mM initial substrate concentration) and across a 7×7 grid of lysate dilution and substrate loading conditions. The resulting pathway-model simulation library was used for the analyses in subsequent panels. (B) Substrate-to-product map of all 30 designed pathways, simulated under the same baseline conditions (*d* = 10; 10 mM initial substrate concentration). Substrates (left) are ordered top to bottom by ascending feedstock cost ($/kg). Products (right) are marked with a diamond if the product is already native to the base lysate model or a circle if novel. Lines connect each substrate to its product through the pathway’s enzymatic steps, with open circles marking added heterologous enzymes and closed circles marking reused native/endogenous enzymes. Line color denotes the biosynthetic module recruited and line thickness scales with peak simulated product yield, calculated as the maximum simulated product titer over the four-hour simulation, normalized to the initial substrate concentration with stoichiometry accounted for. Peak titer may occur before the simulation endpoint if product is subsequently consumed by downstream metabolism. Supplementary Fig. S9 shows the corresponding kinetic profiles and the times at which peak product titers were reached. (C) Range of peak product titers across the 7 × 7 dilution and substrate-loading grid for six representative pathways. For each pathway, the dumbbell plot spans the minimum and maximum peak titer across all 49 simulated conditions; peak titer is defined as the maximum product concentration reached during each four-hour simulation, rather than the endpoint concentration. The vertical tick indicates the peak titer under baseline conditions (*d* = 10; 10 mM initial substrate concentration). The grid search was performed for all 30 pathways (Methods 2.21).

Analysis of the simulated pathway library (*n* = 30) demonstrated that high-yield designs were not restricted to a single metabolic topology. For example, the highest-yielding pathway, pyruvate to isobutanol, required five heterologous enzymes, whereas pyruvate to alanine achieved a similarly high simulated titer using only two. Likewise, productive pathways included both designs that leveraged endogenous lysate metabolism, such as acetate to ethanol, and pathways that operated largely through heterologous reactions, such as lactate to acrylic acid. We therefore asked whether simple structural features of the pathway designs could predict which pathways would achieve high yields. We evaluated four candidate descriptors: pathway length, biosynthetic module, connectivity of the starting substrate to endogenous metabolism, and whether the pathway reused an existing native enzymatic step (Supplementary Fig. S4–S7).

Substrate connectivity initially appeared to be a strong predictor of yield. Pyruvate participated in six native reactions, compared with zero to two for all other tested substrates, and the two pyruvate-derived pathways were the highest-yielding designs, producing alanine at 1.50 mM (15.0% yield) and isobutanol at 1.78 mM (17.8% yield). Across the ten substrates, yield was strongly correlated with substrate connectivity (*r* = 0.81, *p* = 0.004). However, this relationship was driven by pyruvate: excluding it reduced the correlation to *r* = −0.12 (*p* = 0.75), while a rank-based analysis also found no significant relationship (*ρ* = 0.36, *p* = 0.30). Thus, the apparent relationship between substrate connectivity and pathway performance did not generalize across the pathway library.

The remaining descriptors similarly provided limited predictive power. Yield did not differ significantly among biosynthetic modules (*p* = 0.61) or between pathways that did and did not reuse native enzymatic steps (*p* = 0.18). Pathway length showed no relationship with yield by Pearson correlation (*r* = 0.09, *p* = 0.63), although a rank-based analysis identified a modest negative association (*ρ* = −0.39, *p* = 0.031) that persisted after excluding the five-enzyme pyruvate-to-isobutanol pathway (*ρ* = −0.54, *p* = 0.003). Thus, longer pathways tended to produce lower yields, but pathway length alone did not provide a sufficient rule for identifying high-performing designs. Overall, these analyses indicate that simple structural features do not reliably predict pathway performance (Supplementary Table S7), with the exceptional performance of pyruvate-derived pathways representing a substrate-specific advantage rather than a generalizable design rule.

#### 3.4.3 Global optimization identifies universal operating conditions across diverse pathways

Finally, we investigated whether all heterologous pathways respond similarly to optimization of operating conditions, or whether the design space contains pathways that are fundamentally limited irrespective of operating conditions. For each pathway, Claude Code systematically explored two universal variables: substrate loading and lysate dilution, while holding pathway-specific parameters constant, allowing the attainable performance of each design to be characterized across a common operating space (Fig. 7C, Supplementary Fig. S8). Across a 49-point grid spanning dilution factors of *d* = 10-400 and substrate loading of 1-100 mM, each pathway’s best attainable (peak) product titer across the grid ranged from 6.72 × 10⁻^8^ mM (lactate to 2,3-butanediol) to 1.78 mM (pyruvate to isobutanol), nearly an eight-order-of-magnitude span across the pathway library (Supplementary Table S8).

Rather than forming a continuous spectrum of performance, the pathway library separated into three distinct regimes. A small number of pathways (4 of 30: pyruvate to isobutanol, lactate to acrylic acid, glycerol to 1,2-propanediol, and glucose to mannitol) consistently achieved high product titers across nearly the entire parameter space (grid-wide dynamic range 1.6- to 8.7-fold), indicating that they were already operating near their kinetic ceiling and were relatively insensitive to further optimization. At the opposite extreme, 14 of 30 pathways remained near-zero production under all tested conditions, suggesting that their performance was fundamentally constrained rather than under-optimized. These were defined as pathways which were not able to achieve a peak product titer of 0.01 mM under any condition. Between these extremes, the remaining 12 of 30 pathways exhibited broad dynamic ranges (15- to 234-fold across the grid), with optimal operating conditions increasing simulated product titers by more than two orders of magnitude in the most responsive cases. For these pathways, the choice of operating conditions determined whether the pathway was effectively nonproductive or experimentally viable. Some of the responsive pathways in this class include formate to pyruvate (234-fold, increasing from 0.69 µM to 162 µM) and bicarbonate to malate (54-fold, from 5.1 µM to 272 µM), whereas pathways such as pyruvate to isobutanol (301 µM to 1,777 µM, 5.9-fold) and lactate to acrylic acid (764 µM to 1,197 µM, 1.6-fold) exhibited little improvement because they were already operating near their simulated kinetic ceilings.

Together, these results demonstrate that optimization potential varies substantially across heterologous pathway designs and that only a subset of pathways are strongly responsive to global operating parameters such as lysate dilution and substrate loading.

## 4. Discussion

Lysate-based cell-free systems are emerging as versatile platforms for biomanufacturing, biosensing, genetic circuit prototyping, and pathway engineering. Commercial translation now includes cell-free biotherapeutic manufacturing at 4,500 L GMP scale (Boehringer Ingelheim and Sutro Biopharma, 2025) and pilot-scale industrial chemical production at 100 L (eXoZymes Inc., 2026), while academic studies have demonstrated multilayer regulatory circuits and rapid prototyping of multienzyme pathways (Alba Burbano et al., 2023; Karim et al., 2020; Karim and Jewett, 2016; Noireaux et al., 2003; Tickman et al., 2022). Despite this progress, crude lysates remain difficult to engineer predictively because they retain endogenous enzymes, cofactors, and metabolites that can support desired functions while also introducing competing activities (Cardiff et al., 2025; Westenberg et al., 2025). These residual functions can support ATP regeneration, cofactor recycling, and precursor formation, but they can also consume substrates, degrade products, or divert flux away from engineered pathways. Unlike living cells, which continuously exchange mass, energy, and information with their environment and respond dynamically through regulatory networks (Fontana et al., 2018), cell-free reactions are typically implemented as kinetically driven, partially closed systems whose behavior depends on extract composition and reaction conditioning. Kinetic modeling approaches that capture transient global lysate metabolism, rather than only an introduced pathway, are therefore needed to understand and control these interactions.

Here, we developed an integrated framework for automated construction, parameterization, fitting, and interrogation of kinetic models of cell-free metabolism. Previous modeling efforts have demonstrated the utility of mechanistic kinetic models for cell-free metabolism, including models of core endogenous metabolism for pathway optimization (J. P. Martin et al., 2023), transcription–translation dynamics (Tickman et al., 2022), and reconstituted metabolic systems (Hu et al., 2025; Huber et al., 2024). However, translating these approaches into broadly applicable models of crude lysate metabolism has remained challenging because network reconstruction, rate-law assignment, parameter retrieval, and model calibration are labor-intensive. FRENDA addresses these barriers by using measured lysate proteomes to define the enzymatic composition of a system, linking detected enzymes to biochemical reactions and kinetic parameters, and generating an executable model that can be fit to metabolomics measurements. In this study, FRENDA generated iMC057, a 57-reaction kinetic model with 502 parameters, which was fit to 737 metabolite measurements across 48 experimental conditions. A key challenge was that these measurements spanned heterogeneous contexts, including lysate dilution, metabolite supplementation, inhibitor addition, and heterologous enzyme expression. The fitted parameters should therefore be interpreted as parameters that capture dominant behaviors across multiple lysate states rather than as unique, condition-specific biochemical constants. Consistent with the underdetermined nature of large kinetic systems, multiple parameter regimes produced comparably good fits, and filtering based on experimentally observed behaviors reduced the candidate set from 3,600 to 108 parameter sets. Different combinations of kinetic parameters can generate similar observable metabolite trajectories (Stevens and Carothers, 2015). We therefore clustered parameter sets that reproduced the experimentally observed behaviors and selected a representative parameterization from the largest cluster for subsequent simulations. To assess the robustness of model predictions to parameter variation, we subsequently used Monte Carlo sampling to perturb kinetic parameters within the approximate error range reported by the machine-learning-based parameter prediction tool.

Applying this framework to an *E. coli* cell-free lysate demonstrated that endogenous metabolic activity varies dynamically with dilution and metabolite supplementation. This activity is not simply background noise, but coordinated flux through interconnected pathways that can undergo directional switching and network-level reorganization. Notably, dilution did not reduce all endogenous pathways proportionally. Undiluted lysate was dominated by glycolysis/gluconeogenesis, but as the system became more dilute, the model predicted increased contributions from the pentose phosphate pathway. This finding provides a mechanistic basis for experimental observations that highly diluted CFE-based biocatalysts can retain engineered pathway activity while exhibiting reduced background metabolism. Cardiff et al. (2025) found that combining lysate dilution with hydroxycitrate, a citrate synthase inhibitor used to reduce oxidative TCA-cycle flux, reduced background activity more than six-fold. Chowdhury et al. (2024) demonstrated separately that CFE-based biocatalysts remained active after 200-fold dilution and could support increased product synthesis without additional lysate cost. A different physicochemical perturbation was examined by Vilkhovoy et al., who observed that inhibition of oxidative phosphorylation with DNP shifted cell-free carbon flux from glycolysis toward the pentose phosphate pathway to support cofactor regeneration and ATP maintenance (Vilkhovoy et al., 2023). Together, these findings show that cell-free metabolic networks reorganize in response to diverse perturbations. Our results specifically establish dilution as a network-level design variable that alters both the magnitude and distribution of endogenous metabolic flux, rather than merely serving as a reaction-conditioning step.

More broadly, our results support the view that the form and function of a lysate metabolic network are determined by preparation and conditioning rather than by genome content alone. Cell culture conditions, extract processing, dilution, cofactor supplementation, small-molecule inhibition, and heterologous enzyme expression alter the effective concentrations of enzymes and metabolites that define the reaction environment (Garenne et al., 2021b; Hunt et al., 2025; Rasor et al., 2023; Sun et al., 2013). A lysate is therefore not a static reagent but a tunable biochemical network. Simulating how perturbations reshape that network can help identify conditions that exploit beneficial endogenous functions, such as cofactor recycling and precursor regeneration (Yadav et al., 2025; Zou and Bailey, 2024), while limiting activities that consume substrates, degrade products, or divert flux from engineered pathways.

The carbon-conserving malate pathway provided a focused case study of how a heterologous pathway interacts with global lysate metabolism. Cardiff et al. previously showed that dilution, NADH regeneration, and inhibition of citrate synthase with hydroxycitrate could reduce competing endogenous activity and redirect carbon toward an engineered rTCA route. The kinetic model reproduced the principal qualitative trends, including the dependence of malate production on metabolic entry point and the shift away from endogenous oxidative TCA activity with increasing dilution. It also enabled systematic exploration of design variables that would be difficult to assess comprehensively by experiment alone. Substrate titration predicted maximum malate titers of approximately 11.1 mM from oxaloacetate, compared with approximately 1 mM from either pyruvate or serine. Searches across enzyme-expression regimes identified *Mdh* and *Pyc* as influential pathway control points, while metabolite perturbations identified positive control associated with ATP, 2-PG, 3-PG, HCO_3_, and Serine and negative control associated with ammonia. Enzyme stoichiometry is relevant whether pathway enzymes are co-expressed in a resource-limited one-pot reaction or produced separately and combined at defined ratios; prior work on formate-to-serine biocatalysis similarly showed that balancing pathway gene ratios strongly affected amino acid production (Chowdhury et al., 2024). At the same time, the model only weakly reproduced the experimentally observed effects of NADH regeneration and hydroxycitrate, highlighting remaining limitations in representing cofactor consumption, enzyme inhibition, and competing endogenous flux. The value of the model is therefore not that it defines a final optimized process, but that it searches across substrate, metabolite, cofactor, and enzyme-stoichiometry design spaces, identifies plausible regimes for experimental testing, and exposes gaps in mechanistic understanding.

The LLM-guided analysis illustrates a complementary interface between mechanistic modeling and AI-assisted design (H. G. Martin et al., 2023; Noordijk et al., 2024). Mechanistic models provide quantitative representations of biochemical systems, but manually interrogating large, multidimensional design spaces can be challenging. Agentic, code-capable LLMs provide a flexible means of interrogating these models, using their executable structure to formulate hypotheses, perform computational analyses, and reason over simulation results rather than generating predictions independently of the underlying biochemistry. The value of this integration lies in the division of responsibilities: mechanistic models provide the biochemical constraints and quantitative simulation environment, while LLMs provide a natural-language and code-based interface for exploring that environment (Loecker et al., 2026). When provided with a kinetic model of malate production embedded within endogenous metabolism, iMC057, Claude Code could execute and reproduce simulations performed by the authors with quantitative agreement. It then systematically interrogated a multi-objective design space and identified combinations of perturbations predicted to increase malate titers more than 20-fold relative to the base condition. Notably, the strategies identified by the LLM are consistent with experimental findings in the same cell-free platform: lysate dilution and inhibition of competing TCA cycle activity were previously shown to reduce background metabolic activity sixfold (Cardiff et al., 2025). Further integration of experimental measurements could refine model parameters, improve the representation of metabolic responses that are currently less accurately captured, and enable increasingly reliable predictions across a broader range of metabolic engineering strategies.

In principle, cell-free systems could be used to implement a broad range of biosynthetic pathways for converting low-cost feedstocks into valuable specialty and commodity chemicals. Computational approaches for metabolic pathway design and retrosynthesis have provided increasingly sophisticated means of navigating these design spaces by identifying candidate reaction sequences while considering constraints such as stoichiometry, thermodynamics, cofactor balance, and enzyme availability (Chowdhury and Maranas, 2015; Delépine et al., 2018; Finnigan et al., 2021; Upadhyay et al., 2025; Wang et al., 2017). We asked whether an LLM-guided workflow could combine *de novo* heterologous pathway design with automated construction and simulation of kinetic models to quantitatively evaluate candidate pathways in a cell-free context. Claude Code therefore generated 30 candidate biosynthetic pathways for implementation in crude lysate. The LLM used the automated model-construction workflow to assemble and parameterize kinetic models for these pathways, resolving modeling gaps such as missing kinetic parameters through additional reasoning and information retrieval. The resulting models were simulated under standardized conditions and subsequently evaluated across substrate loading and lysate dilution, two design variables common to all pathways. These simulations provided an initial computational screen of pathway performance, identifying predicted product formation across 16 of the 20 target products. They also distinguished pathways with low or negligible predicted production from those with higher predicted titers and greater potential for improvement through optimization.

Comparisons with previously reported experimental implementations provide insight into both the utility and limitations of FRENDA’s pathway predictions. Four representative pathways spanning the three predicted performance classes (Supplementary Table S9) illustrate how simulations can identify opportunities and constraints for cell-free bioproduction, while highlighting biochemical factors not fully captured by the models. These examples contextualize the predictions with existing literature rather than serve as a systematic benchmark of the pathway prototyping workflow.

Endogenous lysate metabolism can both constrain and enable bioproduction. The formate-to-serine pathway, for example, was predicted to produce low titers across all simulated lysate dilutions and substrate loadings, consistent with the low serine titer (0.11 mM from 2 mM formate) reported by Chowdhury et al., 2024, using an *E. coli* lysate-based system. Despite optimization of enzyme expression, lysate dilution, and cofactor regeneration, production remained limited. A subsequent study by Westenberg et al., 2025, substantially improved production using thermophilic enzyme isoforms and heat treatment to remove endogenous lysate proteins. These results suggest that the model’s low-titer prediction reflects, in part, constraints imposed by the endogenous metabolic background, and that interventions beyond lysate dilution may be needed to overcome these limitations. Conversely, the glucose-to-mannitol pathway illustrates how lysate composition may create opportunities not readily accessible in whole cells. Mannitol production from glucose has been engineered in whole-cell systems, but competing native metabolism, particularly lactate production, has limited yields (Wisselink et al., 2004). In contrast, glucose as a feedstock may be particularly well suited to the myTXTL system because its lack of intact membrane-associated phosphotransferase system (PTS) components limits glucose uptake and utilization by endogenous metabolism (Garenne et al., 2019). This effectively isolates the feedstock from much of the native metabolic network, although downstream pathway intermediates remain susceptible to consumption by endogenous glycolytic and gluconeogenic enzymes. Previous demonstrations of cell-free mannitol production from maltodextrin further support the feasibility of the downstream pathway chemistry (Wei et al., 2021).

Another example, the lactate to acrylic acid pathway, shows that favorable kinetic predictions do not guarantee experimental feasibility. Despite predicting high and stable production, the native lactate-to-acrylate pathway requires strict anaerobic conditions because its dehydration enzyme is oxygen-sensitive (Kuchta and Abeles, 1985; Schweiger and Buckel, 1985). Oxygen sensitivity was not represented in the kinetic model and therefore was not reflected in the predicted performance class. However, the LLM independently flagged the oxygen-sensitive lactoyl-CoA dehydratase as a major risk for experimental implementation in its pathway-design notes. Thus, although the simulation alone did not capture this limitation, the broader workflow surfaced it as a consideration for researchers evaluating the pathway for experimental prototyping.

Finally, the glycerol to 1,3-dihydroxyacetone (DHA) pathway highlights the importance of cofactor regeneration as an experimental consideration when interpreting predicted pathway performance. It was predicted to exhibit a wide dynamic range across lysate dilution and substrate loading conditions, which is consistent with cell-free extract experiments demonstrating DHA production across a range of glycerol concentrations, with yields dependent on the strategy used to regenerate NAD⁺ (Zhang et al., 2016). This agreement highlights how the approach might provide an initial framework for identifying experimental variables that warrant optimization.

Although these simulations do not establish experimental feasibility, the ability to rapidly generate, parameterize, simulate, and optimize many candidate pathways provides a means of triaging a large heterologous pathway design space before experimental prototyping. More broadly, coupling LLM-based reasoning with automated model construction and executable kinetic models could enable rapid exploration of bioproduction design spaces across different cell-free metabolic contexts while retaining mechanistic simulation as the basis for computational evaluation. Further experimental characterization across lysate preparations, pathway enzymes, and operating conditions could provide additional quantitative constraints for model parameterization, while extending model construction to a broader range of lysate compositions and operating regimes would expand the biochemical contexts in which these models could serve as substrates for AI-driven design and analysis.

Beyond their utility as engineering platforms, cell-free lysates provide a framework for studying metabolism itself. Lysates retain much of the biochemical complexity of living cells while decoupling metabolism from growth and cellular adaptation, creating a tractable environment for investigating how metabolic networks respond to controlled perturbations. Unlike purified enzyme systems, lysates preserve extensive endogenous metabolic functionality. And, unlike living cells, enzyme levels, metabolites, cofactors, regulatory DNA, and transport into and out of the reaction environment can be manipulated directly. Cell-free systems can also support sophisticated gene regulatory programs, enabling interactions between metabolism and transcriptional control to be studied in well-defined contexts (Alba Burbano et al., 2023; Tickman et al., 2022). Lysate-specific kinetic models may therefore serve not only as design tools for cell-free biocatalysts, but also as reduced-complexity models for investigating principles that govern whole-cell metabolic behavior. In this role, lysates can function as a “metabolic wind tunnel”, in which network-level hypotheses are tested under controlled conditions before being translated to cellular systems. Combining quantitative experimentation, mechanistic modeling, and AI-assisted analysis may thereby help bridge cell-free and cellular biology, enabling both the rational design of next-generation biocatalysts and a deeper understanding of the metabolic and regulatory networks that underlie living systems. Together, these results demonstrate how LLM-based reasoning can be coupled to mechanistic models to navigate multidimensional design spaces, generate testable hypotheses, and integrate information across multiple computational analyses.

## Acknowledgements

The information, data, or work presented herein was funded in part by the U.S. Department of Energy under Award Number DE-SC0023091 and the U.S. National Aeronautics and Space Administration under Award Number C00077406-6. This work is also supported by The Center for Reproducible Biomedical Modeling, which is funded through the National Institutes of Health: National Institute of Biomedical Imaging and Bioengineering under Grant ID P41EB023912. This report was prepared as an account of work sponsored by an agency of the United States Government. Neither the United States Government nor any agency thereof, nor any of their employees, makes any warranty, express or implied, or assumes any legal liability or responsibility for the accuracy, completeness, or usefulness of any information, apparatus, product, or process disclosed, or represents that its use would not infringe privately owned rights. Reference herein to any specific commercial product, process, or service by trade name, trademark, manufacturer, or otherwise does not necessarily constitute or imply its endorsement, recommendation, or favoring by the United States Government or any agency thereof. The views and opinions of the authors expressed herein do not necessarily state or reflect those of the United States Government or any agency thereof.

## Author contributions: CRediT

Margaret Cook: Conceptualization, Data curation, Formal analysis, Investigation, Methodology, Software, Validation, Visualization, Writing – original draft, Writing – review & editing. Diego Alba Burbano: Conceptualization, Data curation, Formal analysis, Investigation, Methodology, Software, Validation, Visualization, Writing – original draft, Writing – review & editing. Ryan Cardiff: Data curation, Investigation, Methodology. Adel Heydarabadipour: Visualization, Resources. Herbert M. Sauro: Project administration, Resources, Supervision. James M. Carothers: Conceptualization, Funding acquisition, Project administration, Resources, Supervision, Writing – review & editing.

## Appendix A. Supplementary data

Supplementary methods.

Supplementary figures.

Supplementary references.

Supplementary tables.

Antimony model file.

## Data availability statement

All code, data, and models necessary to reproduce the results presented in this study are publicly available at https://github.com/carothersresearch/Cell-free-modeling. FRENDA is available as a software package at https://github.com/carothersresearch/FRENDA under the CC BY-NC 4.0 license.

## Declaration of generative AI and AI-assisted technologies in the manuscript preparation process

During the preparation of this manuscript, the authors used ChatGPT (OpenAI) for writing assistance and Claude Code (Anthropic) to support LLM-based computational analyses, including the generation and evaluation of metabolic engineering designs. The authors reviewed and edited the manuscript content and take full responsibility for the content of the published article.

