## Supplemental Information for "Predictive analysis of lysate-based cell-free metabolism enabled by automated construction of mechanistic kinetic models"

### Supplementary Figures



**Figure S1**: Graphical representation of synthetic dataset experiment.

**Figure S2:** Comparison of human-simulated iMC057 under various conditions and Claude Code’s simulations of the same conditions.

**Figure S3:** Full combinatorial effects of T5 individual interventions on final malate production.

**Figure S4**: Relationship between pathway length and simulated product.

**Figure S5:** Simulated product yield across biosynthetic pathway modules.

**Figure S6**: Relationship between substrate connectivity and simulated product yield.

**Figure S7:** Simulated product yield for pathways with and without reuse of native enzymatic steps.

**Figure S8**: Possible peak product yields from all 30 Claude-generated pathways.

**Figure S9**: Kinetic simulations of product formation under base and optimized conditions for all 30 generated pathways.



### Supplementary Methods



**Methods S1**: Analysis of PSO with synthetic datasets



### Supplementary References

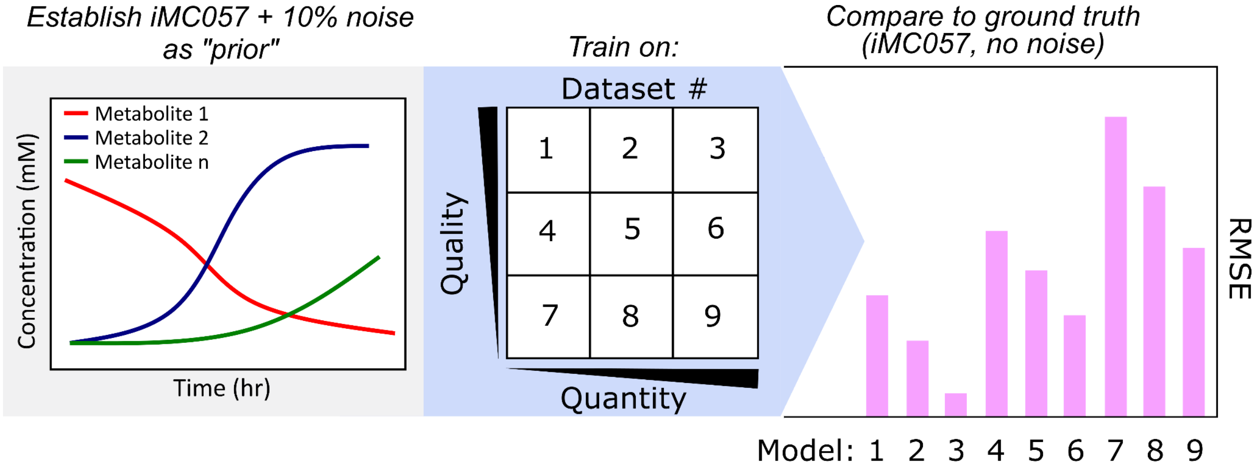


Figure S1: **Graphical representation of synthetic dataset experiment**. The unfit iMC057 model, generated directly by FRENDA, was designated as the ground-truth model, and its simulated four-hour metabolite concentration time courses were used to generate synthetic training datasets. A prior model was constructed by introducing randomized perturbations to the ground-truth model parameters, with perturbation magnitudes selected to reflect the parameter uncertainty observed in the experimentally fitted model. Nine synthetic datasets were generated by varying data quality and quantity across three levels each. Data quality was defined by the relative noise added to the ground-truth metabolite measurements: high (10%), medium (25%), and low (50%). Data quantity was defined by the number of distinct experimental starting conditions represented in the training dataset: high (100 experiments), medium (50), and low (25). The same metabolites and time points were measured across all conditions. The perturbed prior model was independently fitted to each dataset, and the resulting models were compared with the ground truth using root mean square error (RMSE). This experiment assessed the individual and combined effects of data quality and quantity on model recovery, including whether accurate fitting is achievable under realistic experimental constraints.

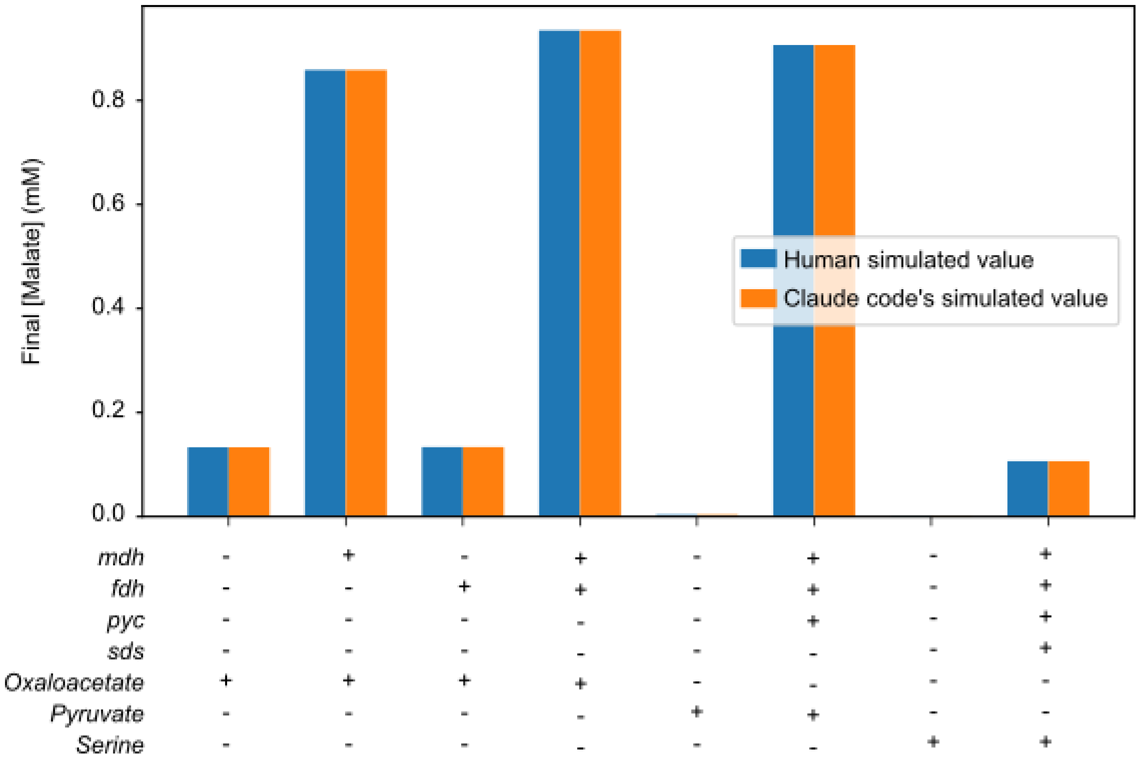


Figure S2: **Comparison of human-simulated iMC057 under various conditions and Claude Code’s simulations of the same conditions.** Final malate concentration after 4 h of simulation, using the single representative fitted parameter set (index 60) at $d = 200$ dilution, computed independently via human-written implementation (blue) and Claude Code's implementation (orange), across eight conditions (no-pathway controls with exogenous oxaloacetate, pyruvate, or serine, and the corresponding single-, double-, and full-enzyme heterologous pathway combinations). The two implementations produced identical final malate values at every condition (agreement to within display precision, <0.0001% difference), confirming that Claude Code's simulation results are not an artifact of implementation choice.

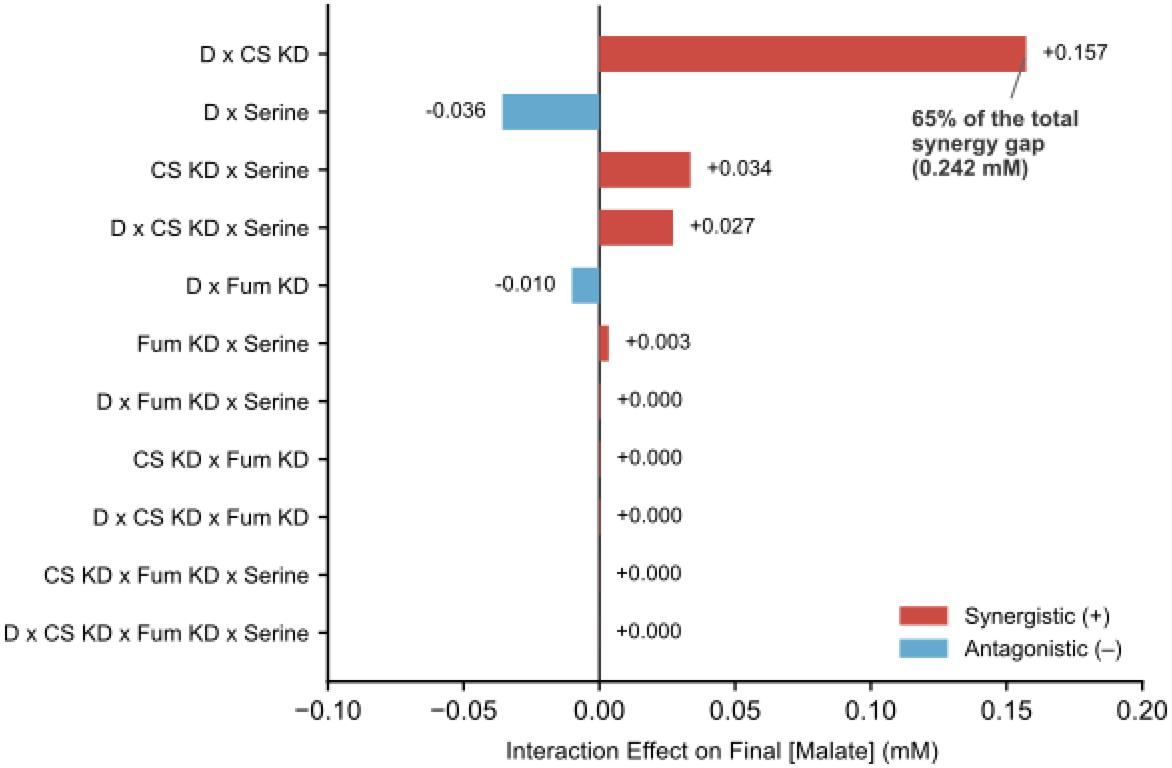


Figure S3: **Full combinatorial effects of T5 individual interventions on final malate production.** Two-way, three-way, and four-way interaction effects among the four levers comprising design T5 (lysate dilution, citrate synthase knockdown, fumarase knockdown, and serine addition), computed from the full $2^4$ = 16-condition factorial design and ranked by magnitude (red = synergistic, positive; blue = antagonistic, negative). The dilution × citrate-synthase-knockdown interaction (+0.157 mM) dominates, accounting for approximately 65% of the total +0.242 mM synergy gap between design T5's actual malate titer and the sum of its four individual single-lever effects; all higher-order (3-way and 4-way) interactions are comparatively minor (≤0.027 mM).

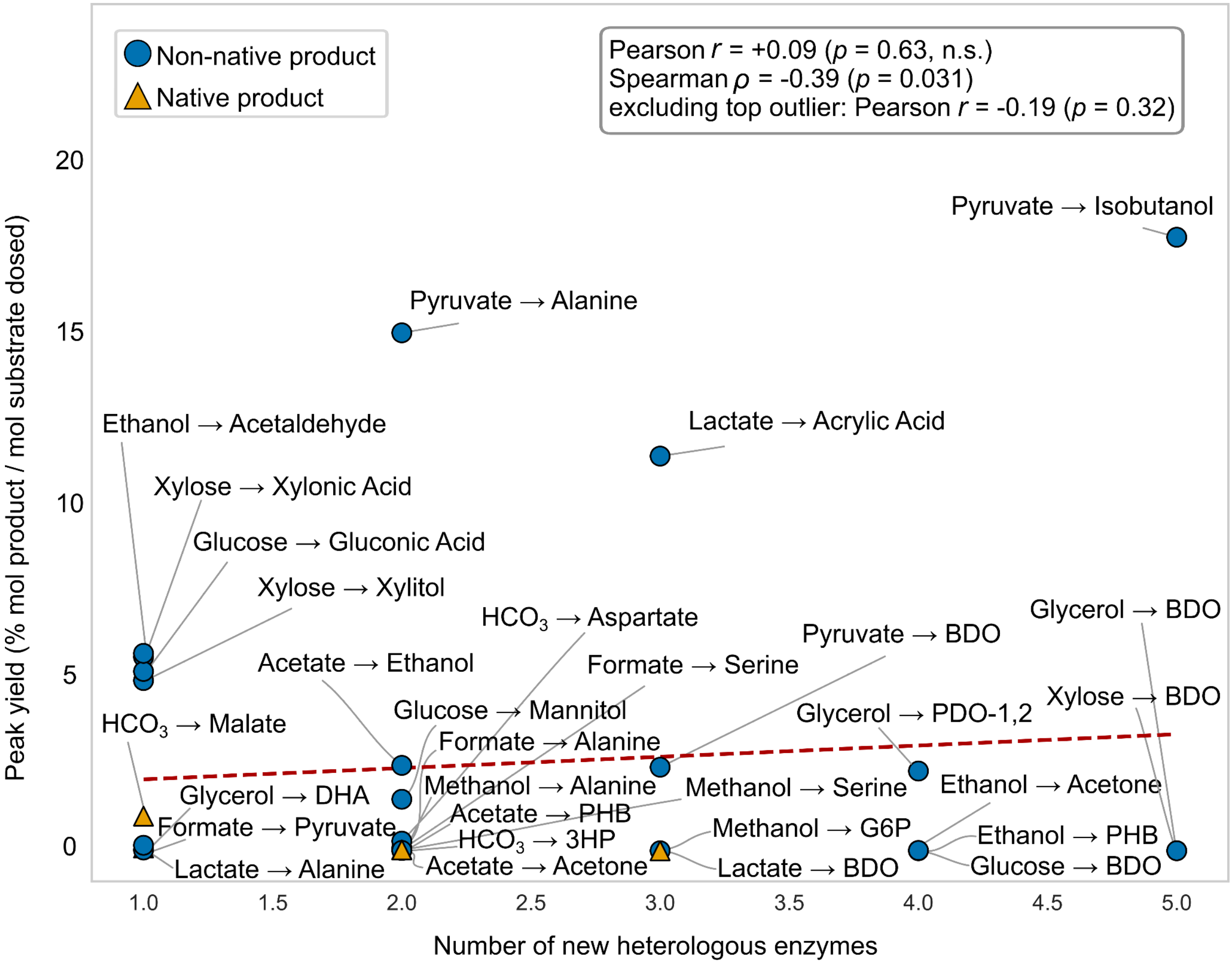


<u>Figure S4:</u> **Relationship between pathway length and simulated product**. Peak yield (% mol product/mol substrate dosed) plotted against the number of new heterologous enzymes (1–5) for each of the 30 Claude Code-generated pathways; marker shape/color indicates whether the final product is already native to the base lysate model. Pathway length was not a reliable predictor of yield: Pearson $r = +0.09$ ($p = 0.63$, n.s.), Spearman $\rho = -0.39$ ($p = 0.031$), and the Pearson correlation sign reverses ($r = -0.19$) when the single highest-yield design (Pyruvate→Isobutanol) is excluded, indicating no stable linear relationship ($n = 30$). All pathways in this analysis were simulated for a reaction duration of 4 hours, at $d = 10$ and an initial substrate concentration of 10 mM.

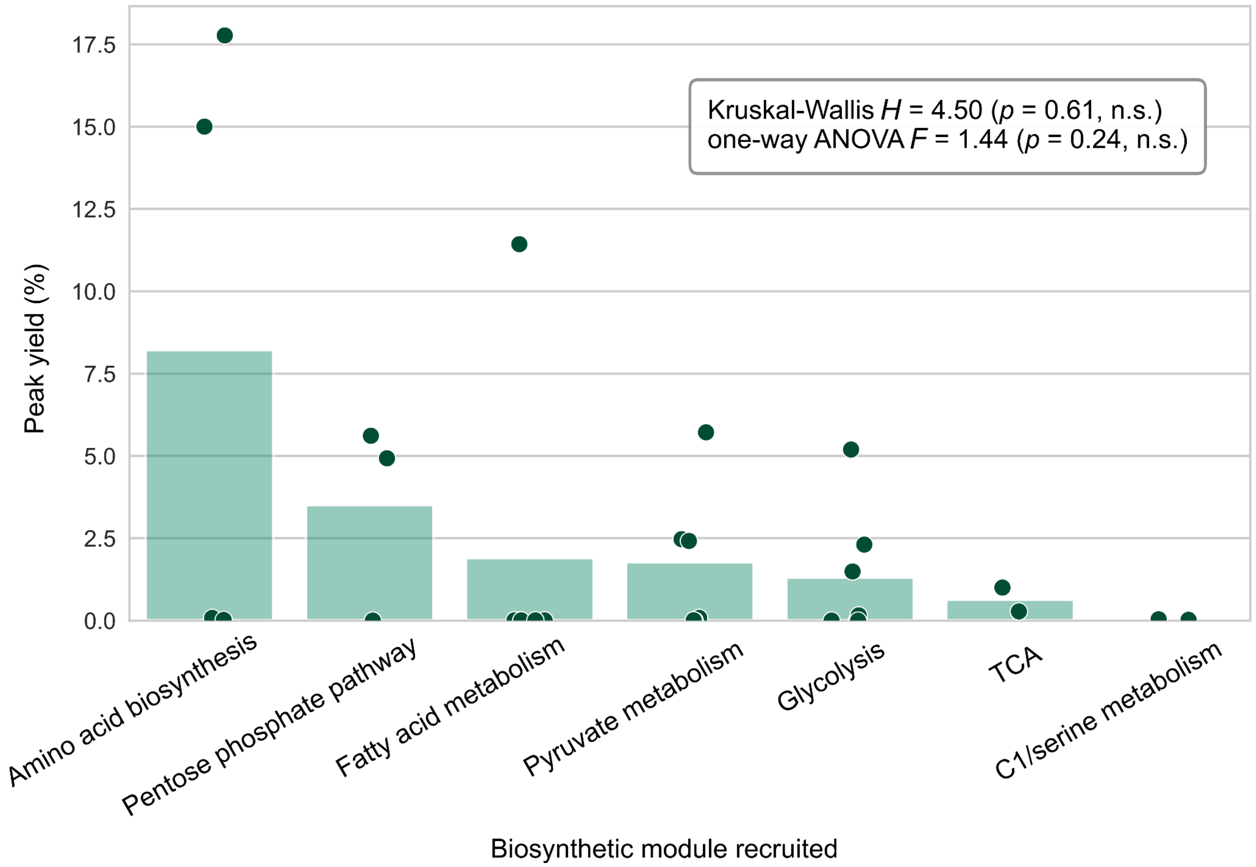


Figure S5: **Simulated product yield across biosynthetic pathway modules**. Peak yield (%) for each of the 30 pathways, grouped by the native biosynthetic module its heterologous steps feed into or draw from (amino acid biosynthesis, pentose phosphate pathway, fatty acid/ketone metabolism, pyruvate metabolism, glycolysis, TCA/anaplerosis, C1/serine metabolism; $k = 7$ groups). Module category did not significantly predict yield (Kruskal-Wallis $H = 4.50$, $p = 0.61$, n.s.; one-way ANOVA $F = 1.44$, $p = 0.24$, n.s.); mean yields ranged from 8.2% (amino acid biosynthesis, $n = 4$) to 0.03% (C1/serine metabolism, $n = 2$). All pathways in this analysis were simulated for a reaction duration of 4 hours, at $d = 10$ and an initial substrate concentration of 10 mM.

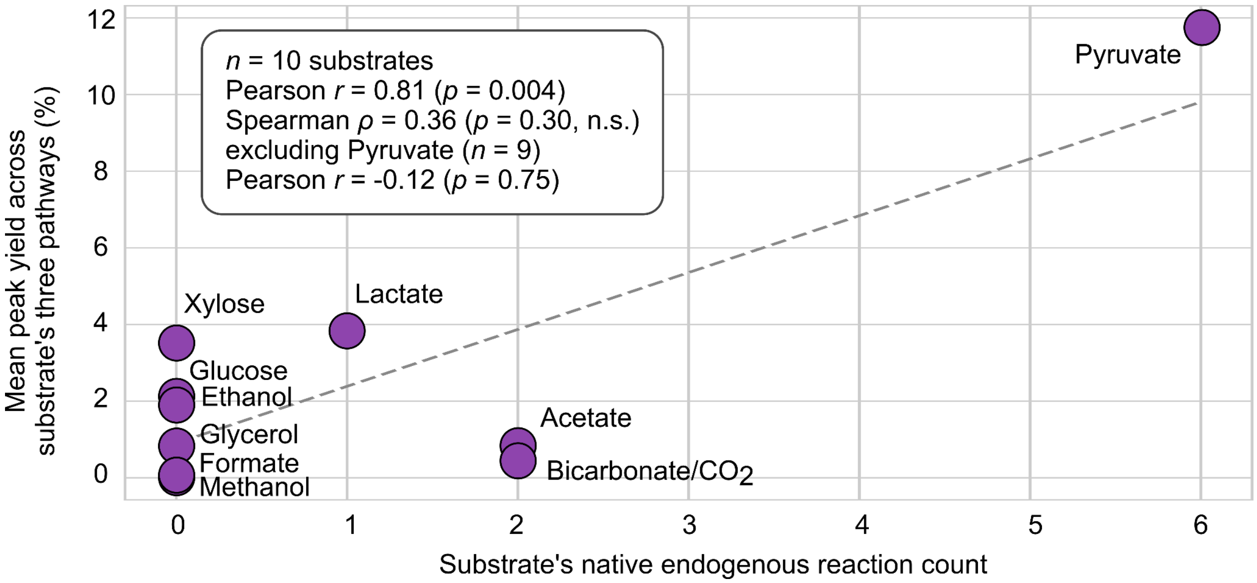



<u>Figure S6:</u> **Relationship between substrate connectivity and simulated product yield.** Relationship between substrate connectivity and simulated product yield. Mean peak yield across each substrate's three pathway designs, plotted against that substrate's number of native endogenous reactions in the base lysate model (a proxy for metabolic connectivity), $n = 10$ substrates. A naive Pearson correlation is strong ($r = +0.81$, $p = 0.004$), but this is driven almost entirely by a single high-leverage point (pyruvate): the correlation collapses ($r = -0.12$, $p = 0.75$) when pyruvate is excluded, and the rank-based Spearman correlation is not significant even with pyruvate included ($\rho = +0.36$, $p = 0.30$, n.s.), indicating substrate connectivity is not a general predictor of yield. All pathways in this analysis were simulated for a reaction duration of 4 hours, at $d = 10$ and an initial substrate concentration of 10 mM.

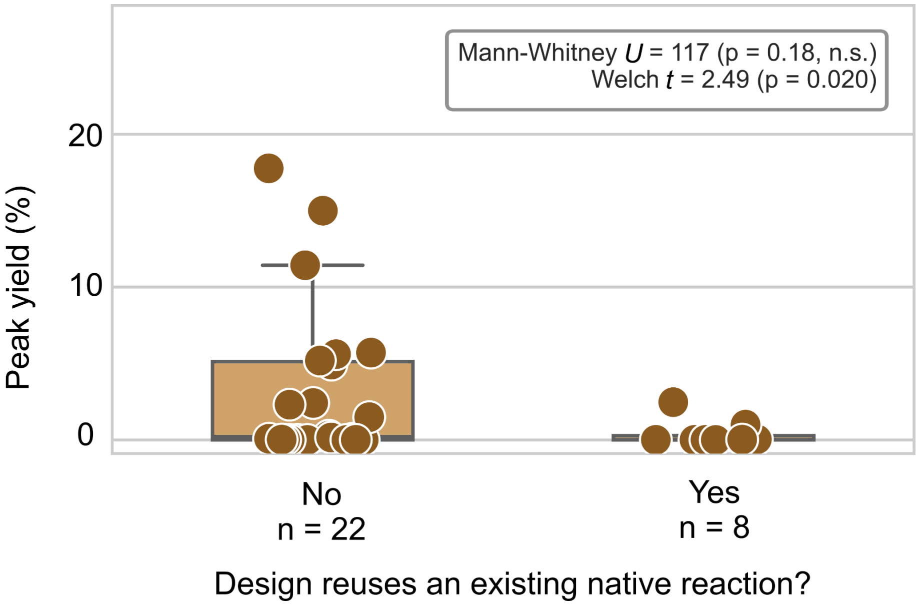

<u>Figure S7:</u> **Simulated product yield for pathways with and without reuse of native enzymatic steps**. Simulated product yield for pathways with and without reuse of native enzymatic steps. Peak yield (%) for pathways built entirely from novel heterologous steps ($n = 22$) versus pathways that reuse at least one existing native reaction/enzyme ($n = 8$). A Welch's t-test suggested a nominally significant difference ($t = 2.49$, $p = 0.020$), but this is driven by right-skewed outliers within the novel-step group (mean 2.50% vs. median 0.22%); the non-parametric Mann-Whitney U test found no reliable difference ($U = 117.0$, $p = 0.18$, n.s.). All pathways in this analysis were simulated for a reaction duration of 4 hours, at $d = 10$ and an initial substrate concentration of 10 mM.

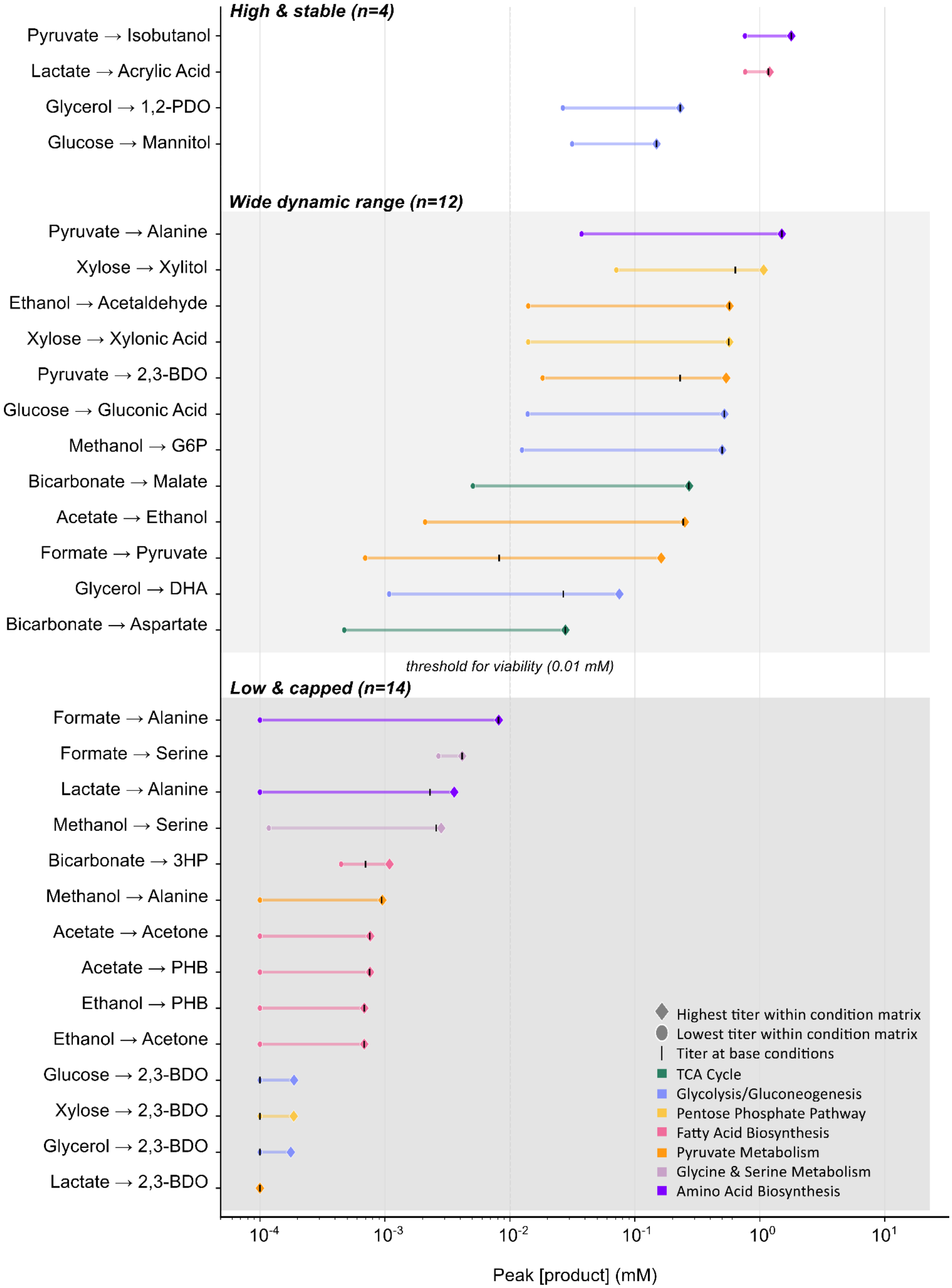


Figure S8: **Possible peak product yields from all 30 Claude-generated pathways.** Range of peak product titer (mM, log scale) achievable by each pathway across a 49-point grid of lysate dilution factor ($d$ = 10–400) and substrate dose (1–100 mM); circles mark each pathway's grid minimum, diamonds its grid maximum, and black tick marks its original as-designed baseline ($d$ = 10, substrate dose = 10 mM). Achievable titer ceilings span more than four orders of magnitude across the library (grid maximum ranging from $6.7 \times 10^{-8}$ to 1.78 mM; median of each pathway's own maximum, 0.051 mM). Pathways are grouped into three regimes: consistently high/near-ceiling regardless of $d$ or dose ($n$ = 4), a wide, $d$/dose-tunable dynamic range ($n$ = 12), and consistently low/capped regardless of $d$ or dose ($n$ = 14), colored by biosynthetic module category.

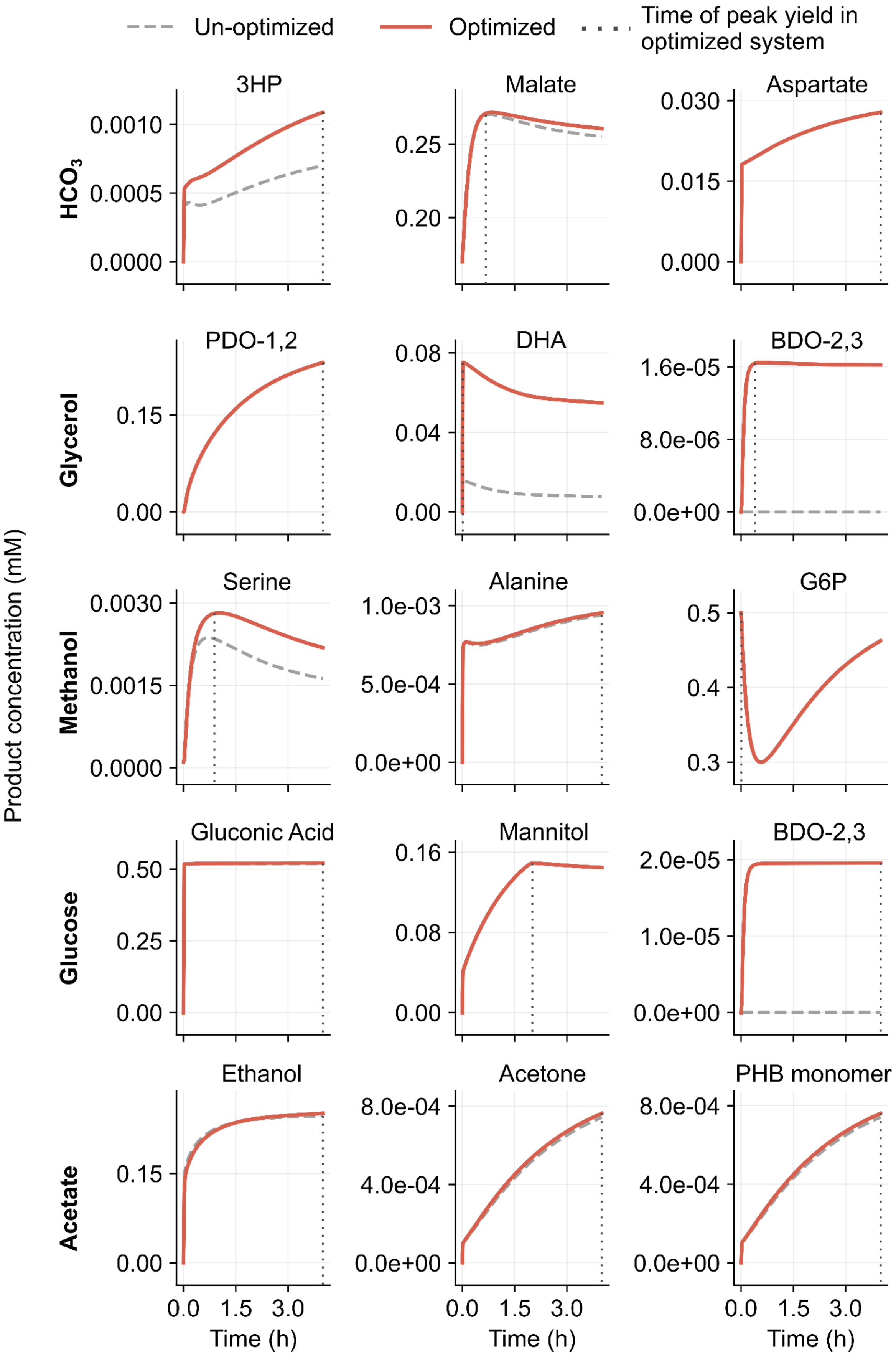

Un-optimized
Optimized
Time of peak yield in optimized system
Product concentration (mM)
$HCO_3$
3HP
0.0010
0.0005
0.0000
Malate
0.25
0.20
Aspartate
0.030
0.015
0.000
Glycerol
PDO-1,2
0.15
0.00
DHA
0.08
0.04
0.00
BDO-2,3
1.6e-05
8.0e-06
0.0e+00
Methanol
Serine
0.0030
0.0015
0.0000
Alanine
1.0e-03
5.0e-04
0.0e+00
G6P
0.5
0.4
0.3
Glucose
Gluconic Acid
0.50
0.25
0.00
Mannitol
0.16
0.08
0.00
BDO-2,3
2.0e-05
1.0e-05
0.0e+00
Acetate
Ethanol
0.15
0.00
0.0 1.5 3.0
Time (h)
Acetone
8.0e-04
4.0e-04
0.0e+00
0.0 1.5 3.0
Time (h)
PHB monomer
8.0e-04
4.0e-04
0.0e+00
0.0 1.5 3.0
Time (h)

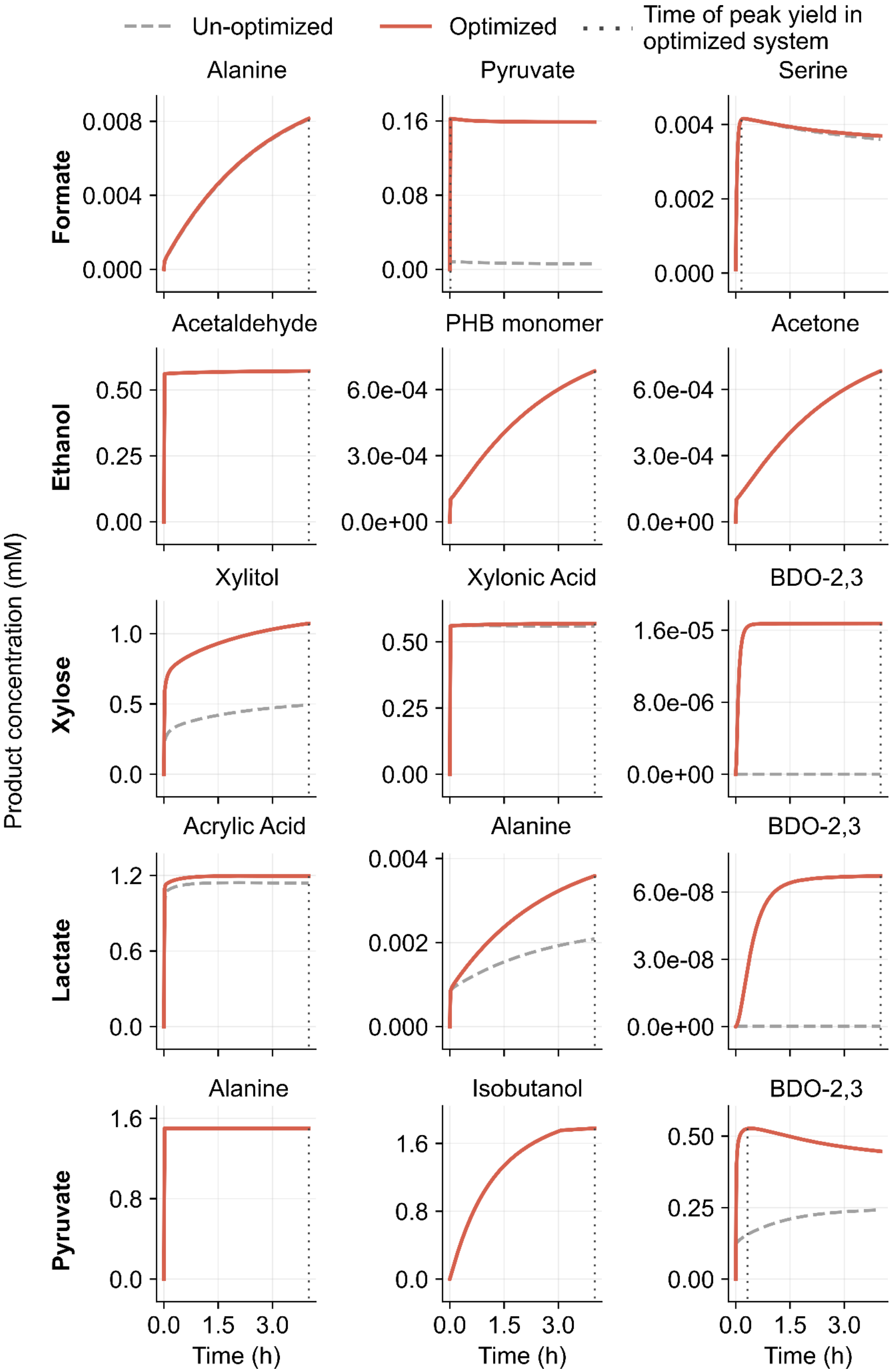

Un-optimized
Optimized
Time of peak yield in optimized system
Product concentration (mM)
Formate
Alanine
0.008
0.004
0.000
Pyruvate
0.16
0.08
0.00
Serine
0.004
0.002
0.000
Ethanol
Acetaldehyde
0.50
0.25
0.00
PHB monomer
6.0e-04
3.0e-04
0.0e+00
Acetone
6.0e-04
3.0e-04
0.0e+00
Xylose
Xylitol
1.0
0.5
0.0
Xylonic Acid
0.50
0.25
0.00
BDO-2,3
1.6e-05
8.0e-06
0.0e+00
Lactate
Acrylic Acid
1.2
0.6
0.0
Alanine
0.004
0.002
0.000
BDO-2,3
6.0e-08
3.0e-08
0.0e+00
Pyruvate
Alanine
1.6
0.8
0.0
0.0 1.5 3.0
Time (h)
Isobutanol
1.6
0.8
0.0
0.0 1.5 3.0
Time (h)
BDO-2,3
0.50
0.25
0.00
0.0 1.5 3.0
Time (h)

<u>Figure S9</u>: **Kinetic simulations of product formation under base and optimized conditions for all 30 generated pathways**. Time-course product concentration (mM) over the 4 h simulated bioproduction window for each pathway, comparing un-optimized (gray dashed; $d = 10$, original substrate dose of 10 mM) and optimized (red solid; the dilution factor and substrate dose that maximized peak titer in a grid search) conditions. Pathways are arranged in a $10 \times 3$ grid, rows corresponding to starting substrate (ordered by ascending feedstock cost, top to bottom) and columns to that substrate's three candidate pathways (ordered by descending optimized peak yield, left to right). Vertical black dashed line indicates the time point at which peak product yield was reached for the optimized condition simulation.

### Methods S1: Analysis of PSO with synthetic datasets

Since PSO can converge to multiple solutions and our system is highly underdetermined, we sought to characterize the likely parameter space. We first selected the top 10% of parameter sets with the lowest RMSE values and calculated correlations among them (Figure 3C). We identified seven clusters of parameter sets with correlations greater than 0.90, each containing at least twenty distinct solutions. The average correlation within these seven clusters was 0.52, suggesting that PSO identified several distinct solutions within an acceptable RMSE range, within 3% of the best-fitting parameter set.

Although the model remains underdetermined, further analysis was conducted to assess whether a global minimum could, in principle, be achieved and to determine the amount and quality of data required to do so. To investigate this, a computational experiment was designed. A kinetic model was first defined as the ground truth, and randomized noise was introduced to all parameters to generate a perturbed (prior) model whose deviation from the ground truth was statistically consistent with that observed in the experimental model (Supplemental Figure S2). This prior model represents a realistic starting point, where parameters are estimated based on best available knowledge but remain inaccurate.

Two synthetic datasets were then generated, varying in data quantity. The conditions included 25 (low) and 100 (high) simulated experiments, where each experiment represents a distinct set of initial conditions. All data was subjected to 10% relative noise, which would be extremely high quality data in practice. The prior model was trained independently on each dataset, and the trained models were subsequently compared to the ground truth to assess accuracy. Both datasets included measurements of the same metabolites, collected at consistent time points across conditions.

As expected, the relative fitness and parameter set correlation increased alongside increasing data quantity (Figure 3F). However, even under the highest-quantity conditions, the optimization did not converge to a single global minimum. Instead, multiple clusters of parameter sets persisted, suggesting that several distinct regions of parameter space can yield comparably good fits to the data. Additionally, the time it took to fit the model increased accordingly with the number of experiments, with 25 experiments taking ~2 days to reach convergence, and 100 experiments taking ~6 days to reach convergence, both using the computing power of 400 CPUs.

To further test whether convergence to a single global solution was theoretically possible, an additional experiment was performed using “perfect data.” In this scenario, concentrations for every metabolite and enzyme were provided at one-minute intervals with no deviation from the ground truth. Only one experiment (ie. one set of initial conditions) was provided in this training set, but the coverage and accuracy was extremely high. When trained in the same methodology as the other two synthetic datasets, the model had not yet converged after 9 days with the computing power of 400 CPUs, unlike the other fits which stabilized earlier (Figure 3F). It is therefore possible that additional computational time could further reduce the RMSE. Nonetheless, distinct clusters of parameter sets remained, though these were more similar to one another than in previous cases.

All generated datasets and code used to run this experiment can be found at https://github.com/carothersresearch/Cell-free-modeling.
